# Ion-specific interfacial organisation and conformational dynamics of fibrinogen: insights from full-length atomistic modelling and experiments

**DOI:** 10.64898/2026.12.17.774773

**Authors:** Aparna Sai Malisetty, Antoine Eyram Kwame, Bernard Essuman, Georgios Kementzidis, Miriam Rafailovich, Yuefan Deng, Lucio Colombi Ciacchi, Dorothea Brüggemann, Susan Köppen-Hannemann

## Abstract

Ion-specific interactions at protein–solution interfaces can modulate intramolecular association and conformational dynamics. For fibrinogen, the molecular interplay between these processes remains incompletely understood, partly because substantial portions of its flexible *α*C regions and N-terminal chain segments are experimentally unresolved. Here, we combine template-assisted AlphaFold2 structure prediction, atomistic molecular dynamics simulations, dynamic light scattering (DLS) and energy-dispersive X-ray spectroscopy (EDS) to investigate the relationship between fibrinogen conformation and ion-specific interfacial organization. Reconstruction of the complete six-chain fibrinogen molecule enabled the identification of compact, extended and asymmetric intermediate conformations characterized by distinct intramolecular interactions between the *α*C domains and N-terminal chain regions. Hydrodynamic calculations revealed that local *α*C-domain dissociation is not necessarily accompanied by global molecular extension. Phosphate-containing environments exhibited pronounced, conformation-dependent ion adsorption and modulation of selected intramolecular contacts without consistently inducing complete *α*C-domain dissociation. Calculated elemental ratios accounting for persistently associated ions and water reproduced the salt-dependent trends observed by EDS. Together, these findings highlight the interdependence of conformational accessibility, intramolecular association and ion-specific interfacial organization. The full-length atomistic model provides a molecular framework for investigating how physicochemical environments modulate the structural and interfacial properties of fibrinogen.

## 1 Introduction

Fibrinogen is a 340 kDa blood plasma glycoprotein that plays a central role in hemostasis, wound healing and tissue regeneration ^1–4^. Its molecular architecture consists of two identical sets of A*α*-, B*β*- and *γ*-polypeptide chains interconnected by 29 disulfide bonds. The six chains form an elongated trinodular structure comprising a central E region and two terminal D regions connected by *α*-helical coiled-coil segments. The flexible C-terminal portions of the A*α* chains extend from the coiled-coil regions and constitute the *α*C regions, which are involved in both intra- and intermolecular interactions. ^2,3,5^

During physiological blood coagulation, thrombin-mediated cleavage of fibrinopeptides A and B (FpA and FpB) exposes polymerization sites that interact with complementary binding pockets in neighboring fibrin molecules. These knob–hole interactions initiate the formation of oligomers and protofibrils, followed by lateral aggregation into fibers and interconnected three-dimensional networks. ^1–3^ Although the molecular mechanisms underlying initial protofibril formation are relatively well established, the structural determinants governing lateral aggregation and fiber maturation remain incompletely understood. In particular, the *α*C regions contribute substantially to the conformational dynamics, intermolecular association, and mechanical properties of fibrin networks. ^4–7^ The *α*C region comprises a flexible *α*C connector and a partially structured *α*C domain. Structural and biochemical investigations suggest that, in native fibrinogen, the *α*C domains associate intramolecularly with each other and with the central E region, involving interactions with the N-terminal portions of the A*α* And B*β* chains. ^4–6^ These interactions are thought to maintain fibrinogen in a relatively compact conformation. During fibrin formation, the release of fibrinopeptides, particularly FpB, facilitates the dissociation of the *α*C domains from the central region, thus increasing their accessibility for intermolecular association. Subsequent *α*C-mediated interactions contribute to lateral protofibril aggregation and fiber maturation. ^4–7^

Beyond its physiological function, fibrinogen has attracted considerable interest as a building block for fibrous biomaterials due to its biocompatibility, biodegradability, and intrinsic cell-interactive properties. ^8,9^ Remarkably, fibrinogen can assemble into fibrillar structures without thrombin-mediated cleavage under suitable physicochemical conditions. Such alternative assembly pathways include surface-induced fibrillogenesis, non-enzymatic polymerization, and self-assembly in defined ionic environments ^9–13^.

Salt-induced fibrinogen self-assembly is particularly attractive for the fabrication of nanofibrous biomaterials because it enables the formation of interconnected fiber networks without enzymatic activation or harsh processing conditions. ^14,15^ However, the resulting supramolecular structures strongly depend on the identity of the ion and the composition of the solution. Although phosphate-containing environments reproducibly promote fibrillogenesis under defined drying-induced assembly conditions, the corresponding chloride-containing systems predominantly produce disordered aggregates. ^16,17^ These observations indicate that fibrinogen self-assembly cannot be explained solely by ionic strength or generic electrostatic screening.

Ion-specific effects on protein stability, solubility, and association have traditionally been discussed in the context of the Hofmeister series. ^18,19^ However, the molecular origin of these effects involves a complex interplay between preferential ion adsorption, protein hydration, electrostatic interactions, and the chemical heterogeneity of protein surfaces. Consequently, the influence of a particular ion on protein association depends not only on its physicochemical properties but also on the local molecular environment of the protein.

Our previous molecular dynamics investigations of the fibrinogen D domain revealed pronounced differences in ion adsorption, hydration, and mobility at the protein–solution interface. ^20^ Specifically, the ion-dependent organization of the protein-associated Stern layer substantially modified the local electrostatic environment and intermolecular interactions. These findings provided a molecular basis for understanding why distinct ionic environments promote different fibrinogen assembly outcomes. However, investigations restricted to individual globular domains cannot capture the large-scale conformational dynamics of fibrinogen or the contributions of its flexible interaction regions. Recent experimental studies have demonstrated that truncation or antibody-mediated masking of the *α*C region abolishes phosphate-induced fibrillogenesis, whereas thrombin-induced fibrin formation remains possible in *α*C-truncated variants. ^21^ These observations identify the *α*C region as a critical determinant of thrombin-independent fibrinogen assembly and suggest that physicochemical modulation of its accessibility may represent an important molecular step preceding fibrillogenesis. A major obstacle to investigating these mechanisms at the atomistic level is the incomplete structural resolution of fibrinogen. Although X-ray crystallography has resolved most of its central and globular regions, substantial portions of the *α*C regions and flexible N-terminal chain segments remain unresolved. ^22^ Their intrinsic conformational flexibility complicates the determination of the experimental structure and limits the applicability of conventional structure-based simulations.

Recent advances in protein structure prediction, particularly AlphaFold2 and its multimeric implementation, provide new opportunities to generate structurally plausible models of experimentally unresolved protein regions. ^23–25^ Nevertheless, predictions of intrinsically disordered and highly flexible regions require careful interpretation and complementary conformational sampling. In the present study, we combine template-assisted AlphaFold2 predictions with atomistic molecular dynamics simulations to investigate the structural organization and conformational dynamics of fibrinogen, including its complete *α*C regions and fibrinopeptides. We hypothesize that distinct ionic environments modulate intramolecular interactions between the *α*C domains and the N-terminal chain regions, thereby influencing the conformational accessibility of assembly-relevant molecular regions.

Specifically, we investigated (i) the structural organization of the experimentally unresolved fibrinogen regions, (ii) the molecular interactions stabilizing compact and extended conformations, (iii) the modulation of these interactions by acidic and distinct ionic environments, and (iv) the conformational dynamics of the complete six-chain fibrinogen molecule. By investigating the molecular interplay between ion adsorption, intramolecular interactions and fibrinogen conformational dynamics, this study aims to establish a structural and mechanistic basis for understanding how physicochemical environments modulate the molecular properties of fibrinogen.

## 2 Methods

### 2.1 Computational Methods

In the following sections, different fibrinogen subunits were used to obtain a complete structural model and to perform molecular dynamics simulations under varying environmental conditions. In Fig. 1, a list of all models used in this work is schematically illustrated. In Fig. 2, the workflow diagram summarizes the simulations, analyses, and outcomes related to the models introduced in Fig. 1.

**Fig. 1.**
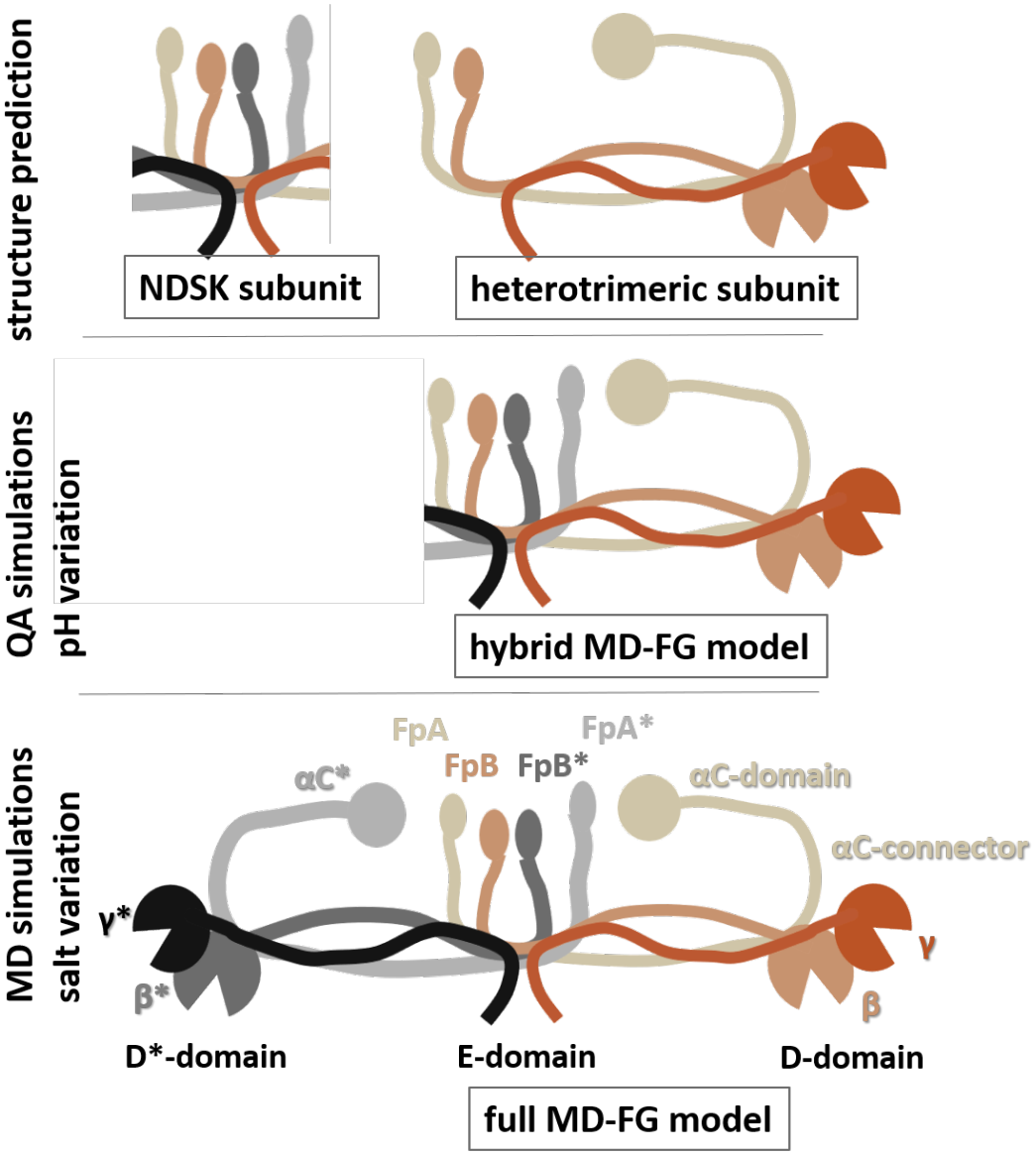
Fibrinogen models. Schematic overview of the fibrinogen templates and subunits used in this work. The six chains of the two symmetric subunits are illustrated in color gradients of gray and orange for the corresponding side of the dimer molecule.

**Fig. 2.**
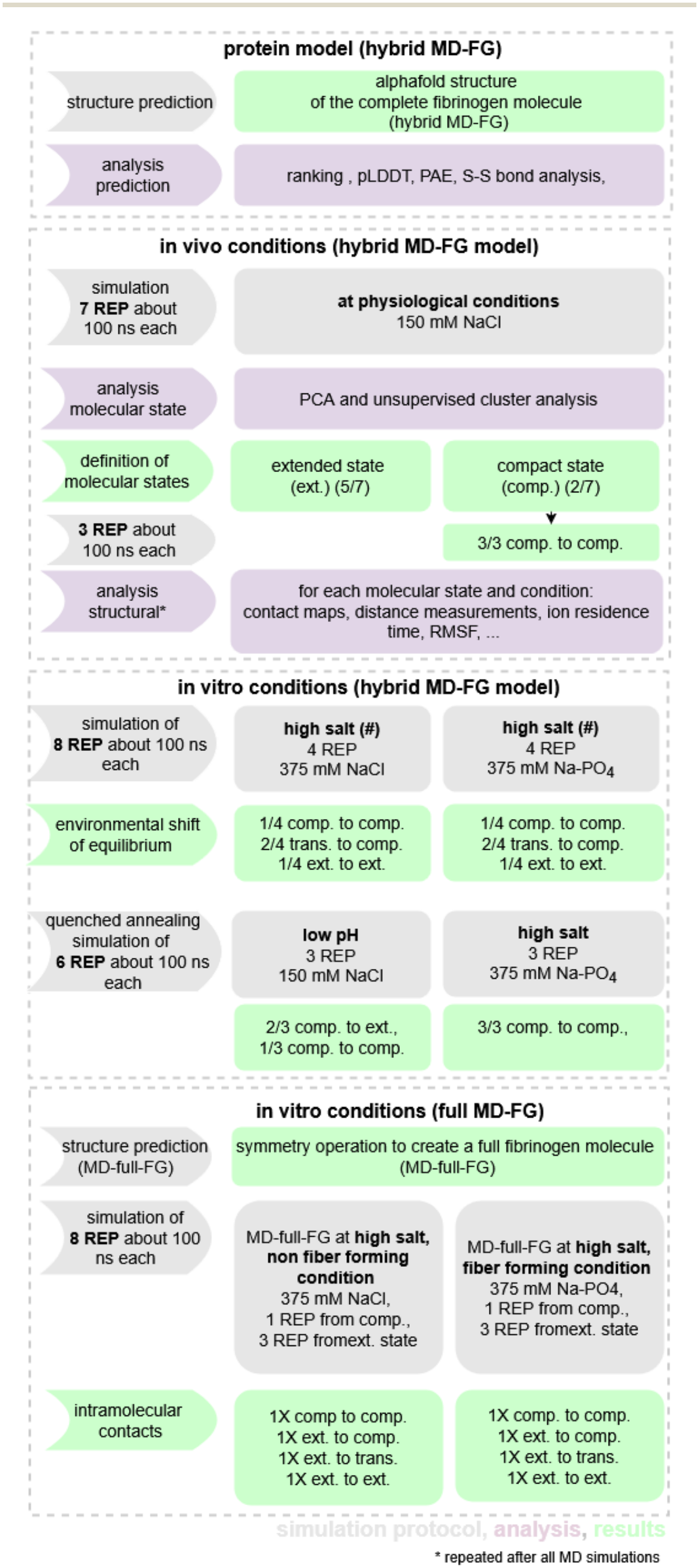
Workflow of simulations. Schematic illustration of all systems for the structure prediction and atomistic molecular dynamics simulations. The conditions and tasks are highlighted in gray, and the methods of analysis in violet. The respective outcomes are illustrated in green. The hybrid MD-FG model datasets of selected *in vitro* conditions marked with (#) were already used for analysis in Kwame et al. ^21^ In this work, they complement the hybrid and full MD-FG datasets by providing additional statistics but are not discussed individually.

#### 2.2.1 Template-assisted structure prediction of fibrinogen

The experimentally resolved human fibrinogen structure (Protein Data Bank entry 3GHG) ^22^ served as the structural basis for modeling the unresolved *α*C regions and the N-terminal chain segments. Protein structure predictions were performed using AlphaFold2-Multimer as implemented in ColabFold. ^23–25^ Predictions employed single-sequence mode and six recycling iterations. Custom structural templates were selected based on sequence similarity and structural relevance. These included the experimentally determined human fibrinogen structure (PDB ID: 3GHG), ^22^ the bovine *α*C-domain structure (PDB ID: 2BAF), ^26^ previously reconstructed human fibrinogen models, ^27^ homology models generated using SWISS-MODEL, ^28^ and an AlphaFold-predicted fibrinogen structure with sequence similarity in the tandem-repeat region of the *α*C connector (AlphaFold database entry AF-A0A6J3FFW7-F1). The complete human fibrinogen molecule comprises 2964 amino acid residues distributed across six polypeptide chains. ^29^ Owing to computational sequence length limits, structure prediction was performed separately for two structural components:

1. one complete heterotrimeric fibrinogen subunit, comprising A*α* residues 1–610, B*β* residues 1–461, and *γ* residues 1–411.
2. the central E region incorporating the N-terminal disulfide knot (NDSK), comprising A*α* residues 1–126, B*β* residues 1–161, and *γ* residues 1–96, together with the corresponding segments of the opposing subunit (A*α*\* residues 1–73, B*β*\* residues 1–105, and *γ*\* residues 1–45).

One ranked model was generated for the complete heterotrimeric subunit, whereas five ranked models were generated for the NDSK-containing E region. Structural confidence was evaluated using the predicted local distance difference test (pLDDT) and predicted aligned error (PAE). The preservation of native disulfide connectivity and experimentally established structural features were additionally considered during model selection.

#### 2.1.2 Construction of the atomistic fibrinogen models

The selected heterotrimeric fibrinogen structure and NDSK-containing E-region model were structurally aligned and combined to generate a hybrid fibrinogen model, subsequently referred to as the hybrid MD-FG model. The hybrid MD-FG model comprises one complete heterotrimeric subunit and the truncated N-terminal chains of the opposing subunit. This architecture preserves the central NDSK connectivity and includes 20 of the 29 native fibrinogen disulfide bonds. Protonation states of titratable amino acid residues were assigned using the H++ web server. ^30–32^ At pH 7, the resulting MD-FG model exhibited a net charge of *−*10 *e*. The structure was initially relaxed during a 100 ns molecular dynamics simulation in aqueous solution containing 150 mM NaCl. To investigate the conformational dynamics of both *α*C regions within the complete fibrinogen molecule, the relaxed MD-FG structure was subsequently extended by symmetry operations. The resulting full-length fibrinogen model comprises two complete heterotrimeric subunits and all 29 native disulfide bonds. Throughout this work, the term *full MD-FG model* refers to the native six-chain molecular architecture rather than an intermolecular assembly of two fibrinogen molecules.

#### 2.1.3 Molecular dynamics simulations

Atomistic molecular dynamics simulations were performed to investigate fibrinogen conformational dynamics under physiological, acidic, and elevated-salt conditions. The non-polarized AMBER14 force field was used to describe the bonding and nonbonding parameters, with TIP3P as the water model for explicit solvent. In the present work, we employ the Electronic Continuum Correction (ECC) approach in all simulations, in which the net charges of charged amino acids and salt ions are scaled by 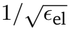, leading to reduced (correctly screened) Coulomb interactions ^33,34^. The scaled ECC charges of negative and positive amino acids are taken from Duboue et al. ^35^ and are listed in our previous paper. ^20^ All GROMACS input files were created with the CHARMM-GUI solution builder. ^36–38^ Parameters for phosphate anions were taken from Kashefolgheta and Vila Verde. ^39^ At pH 7, the phosphate ion exists in two charge states: *−*1 *e* (dihydrogen phosphate, DHP) and *−*2 *e* (monohydrogen phosphate, MHP). The fraction of MHP and DHP representing physiological pH conditions was calculated using the Henderson–Hasselbalch equation. All simulation cells contain the predicted FG structure, randomly placed ions (phosphate ions are placed using the gmx insert GROMACS command), and an explicit TIP3P water solvent.

First, all input systems were energy-minimized using the steepest descent algorithm until the forces converged to *<* 1000 kJ/mol/nm to remove steric clashes. This was followed by NVT equilibration at a constant temperature of 300 K, maintained using the V-rescale thermostat for 1 ns with position restraints on the backbone and side-chain atoms of the protein. Subsequently, NPT equilibration was conducted at a constant temperature of 300 K and a pressure of 1 bar for 1 ns using the Berendsen barostat. The final production simulations were performed in the NVT ensemble for 100 ns.

For the initial characterization of conformational states, seven independent 100 ns simulations of the hybrid MD-FG model were conducted at pH 7 in the presence of 150 mM NaCl. The influence of salt identity was investigated by simulating representative compact and extended full MD-FG conformations in NaCl and sodium phosphate solutions at a nominal salt concentration of 375 mM. Compact starting conformations were simulated for 100 ns, while three independent simulations of 200 ns were performed for each salt system starting from extended conformations. All graphical representations of MD trajectories and snapshots were performed using Visual Molecular Dynamics (VMD). ^40^ The data were analyzed using MDAnalysis tools ^41,42^ and internal Python scripts.

#### 2.1.4 Quenched annealing simulations

Quenched annealing simulations were employed to explore conformational rearrangements that were not accessible within conventional molecular dynamics trajectories. Each temperature cycle lasted 10 ns. In each cycle, the system was heated to 500 K using a 1 ns temperature ramp.

After 2 ns at high temperature, the system was cooled to 300 K using a linear 1 ns temperature ramp. Between heating phases, a 6 ns baseline simulation at 300 K was performed. Repeated annealing cycles were applied over a total simulation time of 100 ns per replica. Representative compact MD-FG conformations were investigated at pH 3 and pH 7, and under elevated sodium phosphate conditions. Three independent replicas were performed for each investigated condition. These simulations were used to explore accessible conformational rearrangements rather than to determine equilibrium state populations or transition kinetics.

#### 2.1.5 Conformational analysis and clustering

The conformational dynamics of fibrinogen was characterized using the minimum distances between the *α*C domain (A residues *α* 392-610) and the N-terminal residues 1–20 of the A*α*, B*β*, A *α* * and B *β* * chains, later referred to as NT-A, NT-B, NT-A* and NT-B*, respectively (Fig. 1). Principal component analysis (PCA) was performed using these four distance-based descriptors extracted from the seven independent MD-FG trajectories under physiological ionic conditions. The resulting conformational data were projected onto the first two principal components and subsequently clustered using hierarchical density-based spatial clustering of applications with noise (HDBSCAN). Representative structures were selected from the identified clusters to perform further molecular dynamics simulations under the listed elevated conditions (Fig. 1) and to characterize the molecular features that distinguish compact and extended conformations.

#### 2.1.6 Calculation of the hydrodynamic radius (*R*_*H*_)

Final snapshots of representative fibrinogen conformational states were used to calculate the molecular length *L*, the radius of gyration *R*_*g*_ , and the hydrodynamic radius *R*_*H*_ with HYDROPRO. ^43^ Values were calculated using two approaches implemented in HYDROPRO. For the calculation of the atomic-model (atomic-level PHM), an elemental radius of 2.9 Å was used. For the calculation of the bead-model (residue-level PHM), an elemental radius of 6.1 Å was used. In both cases, a molecular weight of 340 kDa was assumed for fibrinogen, and water at 25 ^°^C with a default solvent viscosity of *η*_solvent_ = 0.1 mPa s was used.

#### 2.1.7 Analysis of intramolecular contacts and ion adsorption

Persistent intramolecular contacts involving the *α*C domain were identified using a distance threshold of 5 Å and a minimum contact occupancy of 50% of the trajectory analyzed. Interactions were classified according to the physicochemical properties of the participating amino acid residues, including charged, polar, aromatic, and hydrophobic contacts. Ion-protein interactions were analyzed using an analogous distance-based approach. Protein sites that exhibit ion occupancy within 5 Å for more than 50% of the analyzed trajectory were identified as preferential ion-association regions. The selected cutoff point was intended to capture both close ion–protein contacts and solvent-separated associations within the near-surface ionic environment. ^20^ Ion-association patterns were superimposed on intramolecular contact maps to investigate the spatial relationship between preferential ion adsorption and assembly-relevant fibrinogen interaction regions.

Access to all conformational states of a nonspherical, multidomain molecule requires extensive sampling and is beyond the scope of this manuscript. Rather, we aim to provide robust statistics for the two conformations addressed here. Based on a total of 29 MD simulations of the hybrid and full MD-FG models (of 100– 200 ns each), using both classical MD and quenched annealing, we report interaction motifs for the molecular states and interaction maps for ion-specific adsorption.

### 2.2 Experimental methods

#### 2.2.1 Preparation of fibrinogen and salt solutions

Fibrinogen, a research material derived from human blood plasma, was provided by Biotest AG (Biotest, Dreieich, Germany) ^44^. Fibrinogen was dissolved in sterile water and dialysed overnight against 10 mM Tris buffer (Carl Roth, Karlsruhe, Germany) at pH 7.0 using cellulose dialysis membranes with a molecular weight cut-off of 14 kDa (Sigma–Aldrich) to remove low-molecular-weight compounds, as described previously by Kwame et al. ^17^ All buffers and salt solutions were prepared using deionised water from a TKA water purification system (Thermo Fisher Scientific, Schwerte, Germany). Sodium phosphate stock solutions were prepared by mixing NaH_2_PO_4_ and Na_2_HPO_4_ (Carl Roth, Karlsruhe, Germany). Sodium chloride (NaCl, VWR, Darmstadt, Germany) was dissolved in deionised water. Fibrinogen stock solutions were mixed with the respective salt solutions to obtain the desired final protein and salt concentrations. The pH was adjusted using HCl or NaOH (VWR, Darmstadt, Germany) and monitored using a pH meter (pH 50, Violab, Italy).

#### 2.2.2 Dynamic light scattering measurements

Dynamic light scattering (DLS) measurements were performed to investigate the effects of pH, protein concentration, and salt identity on the hydrodynamic radius (*R*_*H*_) of fibrinogen in solution. Samples were prepared at final fibrinogen concentrations of 0.5 and 1 mg/mL in 5 mM Tris containing either 150 mM sodium phosphate or 150 mM sodium chloride. Measurements were conducted at pH 5.0 and 7.4 directly after sample preparation (*t* = 0 h). Following our previously established protocol ^17^, DLS measurements were performed using a Zetasizer Nano ZSP (Malvern Panalytical, Worcestershire, United Kingdom) equipped with a 633 nm He–Ne laser at a scattering angle of 173^°^ (backscatter configuration). Samples were equilibrated at 25 ^°^C for 3 min prior to data acquisition. Each measurement comprised 10–15 runs. For each experimental condition, three independent samples were prepared and measured in triplicate, yielding nine measurements per condition. The apparent hydrodynamic radius was calculated from the translational diffusion coefficient *D* using the Stokes–Einstein relation:

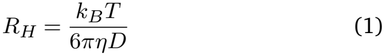

where *k*_*B*_ is the Boltzmann constant, *T* is the absolute temperature and *η* is the dynamic viscosity, approximated by that of water at 25 ^°^C (0.89 mPa s). The Z-average hydrodynamic diameter was determined by cumulant analysis using the instrument’s software and divided by two to obtain the hydrodynamic radius. The results are reported as mean *±* standard deviation.

#### 2.2.3. Sample preparation and EDS analysis

Fibrinogen precipitates for energy-dispersive X-ray spectroscopy (EDS) were prepared following our previously established protocol ^17^. Round glass coverslips with a diameter of 15 mm (VWR, Darmstadt, Germany) were cleaned in an air plasma for 2 min using a plasma cleaner (Diener electronic GmbH, Ebhausen, Germany). Fibrinogen stock solutions (100 *µ*L) were mixed with the respective salt solutions (100 *µ*L) on the plasma-cleaned glass substrates, resulting in final concentrations of 2.5 mg/mL fibrinogen and 150 mM sodium phosphate or sodium chloride. The samples were dried overnight at 25 ^°^C and 30% relative humidity in a humidity chamber (Memmert, Schwabach, Germany). The dried samples were crosslinked by exposure to formaldehyde vapor for 2 h in a sealed Petri dish containing 1 *µ*L of 37% formaldehyde solution (AppliChem GmbH, Germany) per cm^3^ of chamber volume. After airing in a fume hood for 30 min, the samples were rinsed with 1 mL of deionized water for 15 min, exchanging the water every 5 min, and subsequently dried.

EDS measurements were performed on uncoated samples using a Quattro S scanning electron microscope (Thermo Fisher Scientific, Waltham, USA) operated in low-vacuum mode at 75 Pa. An accelerating voltage of 10 kV and a working distance of 10 mm were used. EDS spectra were acquired by mapping selected sample regions. Elemental ratios were calculated from atomic percentages (at %) and averaged over five different measurement positions per sample. These ratios were used to compare the elemental composition of fibrinogen precipitates prepared under different ionic conditions with that derived from molecular dynamics simulations.

## 3. Results and discussion

### 3.1 Atomistic reconstruction of experimentally unresolved fibrinogen regions

The structural prediction of fibrinogen was initially performed for one complete heterotrimeric subunit and the NDSK-containing central E region. This modular approach enabled reconstruction of the flexible *α*C region and N-terminal chain segments while preserving the experimentally established architecture of the coiled-coil and globular domains. During successive AlphaFold2 recycling iterations, the predicted structure of the heterotrimeric subunit exhibited progressive changes in structural confidence (Fig. S1). The B*β* and *γ* chains displayed comparatively high confidence, particularly within the experimentally resolved globular and coiled-coil regions. In contrast, the *α*C region exhibited substantially lower pLDDT values during the initial recycling iterations. After six recycles, several portions of the *α*C domain reached pLDDT values between 50 and 70, suggesting improved but still limited local structural confidence. Analysis of the predicted aligned error revealed comparatively low uncertainties in the relative positioning of the B*β* and *γ* chains, whereas the *α*C region exhibited substantially higher positional uncertainties. These findings are consistent with the pronounced flexibility of the *α*C region and highlight the limitations of assigning a unique static structure to this part of fibrinogen.

For the NDSK-containing E region, five structural models were generated (Fig. S2). The first two ranked models exhibited higher local structural confidence and lower predicted alignment errors than the remaining models. In addition to structural confidence, the interchain disulfide-bonding network stabilizing the six-chain molecule was used as a criterion for model selection. Rank 2 preserved native NDSK disulfide connectivity and was chosen for further model construction. The combined structural alignment of the selected models yielded the hybrid MD-FG structure shown in Fig. 3. After relaxation under physiological ionic conditions, the MD-FG model preserved the characteristic coiled-coil architecture and globular D-domain organization of fibrinogen. The reconstructed N-terminal A*α* and B*β* segments adopted flexible loop-like conformations, consistent with their experimentally established structural disorder. The *α*C connector exhibited repeated loops and turns enriched in proline residues. Analysis of the dihedral angles of the backbone revealed a substantial contribution of the conformations characteristic of polyproline II (PPII) structures (Fig. 3). This is consistent with the sequence composition of the *α*C connector, which contains tandem repeats enriched in glycine, serine, threonine and proline. ^45,46^ The *α*C domain adopted a comparatively compact structure that contains a disulfide-stabilized hairpin-like arrangement involving residues A*α*425–503. This structural characteristic is consistent with experimentally characterized elements of the bovine *α*C domain and previous biophysical investigations of *α*C-domain organization. ^5,26,46^ Collectively, these observations support the structural plausibility of the reconstructed fibrinogen model. Nevertheless, moderate confidence and elevated positional uncertainty of the *α*C region indicate that the predicted structure should be considered a starting configuration for conformational sampling rather than a uniquely determined native conformation.

**Fig. 3.**
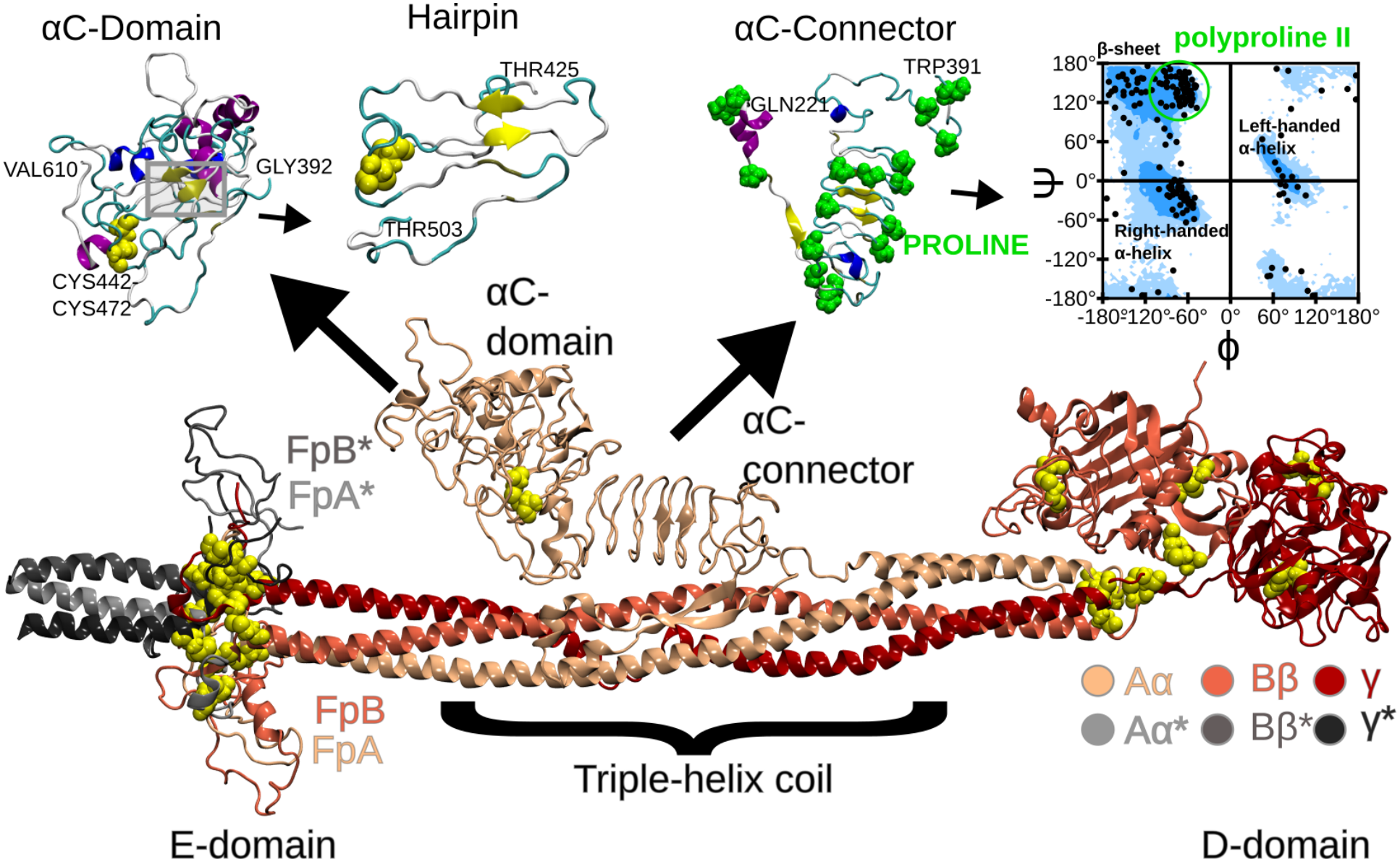
Structural reconstruction of fibrinogen and its *α*C region. Molecular snapshot of the hybrid MD-FG model with zoomed views (from left to right) into the *α*C domain, the hairpin-like structure composed of *β*-strands (residues 425–503), stabilized by a disulfide bond, and the *α*C connector region, highlighting the proline residues in green. In the Ramachandran plot the proline rich *α*C connector region appears in the poly-L-proline (PPII) conformation.

### 3.2 Conformational state definition

#### 3.2.1 Identification of compact and extended fibrinogen conformations

The initial hybrid MD-FG structure exhibited an extended conformation in which the *α*C domain was spatially separated from the N-terminal chain regions of the central E domain (Fig. 3). To investigate the conformational accessibility of alternative states, seven independent molecular dynamics simulations were performed under physiological ionic conditions (Fig. 2). The resulting trajectories were analyzed using four distance-based descriptors characterizing the proximity of the *α*C domain to the N-terminal A*α* and B*β* regions of both fibrinogen subunits. The first two principal components represented 96% of the total variance of the selected conformational descriptors. Density-based clustering identified three different conformational clusters (Fig. 4). Clusters 1 and 2 exhibited a close association between the *α*C domain and the N-terminal A*α*\* and B*β*\* regions of the opposing subunit. Minimum distances below 5 Å were maintained for substantial portions of the corresponding trajectories. In the compact states, the *α*C domain restricted the accessibility and mobility of the opposing N-terminal A*α*\* and B*β*\* segments.

**Fig. 4.**
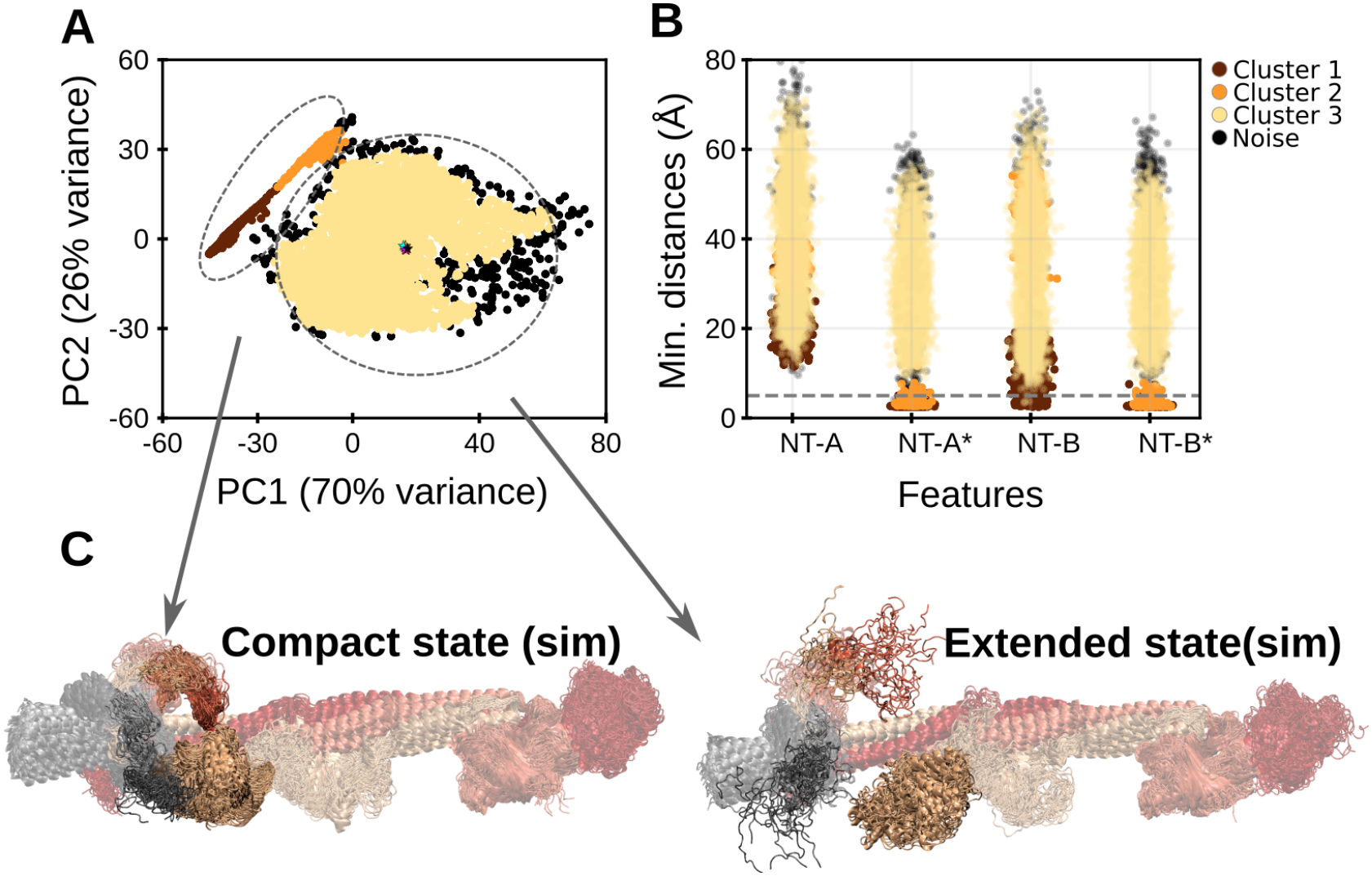
Identification of compact and extended conformations. Principal component analysis (PCA) of the hybrid MD-FG model based on seven replicas (100 ns each) under physiological conditions. (A) Scatter plot of PC1 versus PC2, which explains 96% of the total variance. Each point represents a simulation frame, colored by HDBSCAN cluster assignment, revealing three conformational states. Clusters 1 and 2 show narrow distributions, whereas cluster 3 is broadly distributed along both PCs. (B) Minimum-distance distributions for the four N-terminal features NT-A, NT-B, NT-A*, and NT-B* (residues 1–20 of each chain). Each point corresponds to a single time point from one of the seven replicas, with colors indicating cluster assignment. (C) Multiframe alignment snapshots of two representative replicas from clusters 2 and 3. Based on the PC1 variation and the corresponding changes in the distance between the *α*C domain and the N-terminal sequences FpA* and FpB*, we define these clusters as compact and extended configurations, respectively.

However, the two compact clusters differed primarily in the spatial proximity of the N-terminal regions that belong to the complete heterotrimeric subunit. These differences indicate that the compact state itself encompasses multiple conformational arrangements rather than a single rigid molecular configuration. Representative structures further revealed pronounced differences in the conformational flexibility of the N-terminal chain regions of the same trimeric subunit. In dimeric form, these terminal regions would be attracted by the mirrored *α*C domain. Therefore, representative structures from cluster 2 were used as starting points for further simulations; however, all N-terminal interaction profiles are reported for the hybrid-system simulations. Cluster 3 was characterized by comparatively large distances between the *α*C domain and all four N-terminal regions, ranging approximately from 10 to 80 Å. This group corresponds to an extended conformation in which the *α*C domain does not establish persistent contacts with any of the fibrinopeptide-associated regions.

In the extended state, these regions exhibited an increased conformational flexibility, particularly within the FpB-associated segments. These results demonstrate that the reconstructed fibrinogen model can access both compact and extended conformations under physiological ionic conditions. The observed structural heterogeneity is consistent with a dynamic interaction network involving the *α*C domain and the central E region. Importantly, the identified clusters describe conformational states sampled within the available trajectories and should not be interpreted as quantitative equilibrium populations.

#### 3.2.2 Molecular interactions stabilizing the compact fibrinogen conformation

Representative compact-state configurations were used as initial structures for three additional replica simulations of 100 ns each under physiological conditions. Analysis of persistent intramolecular contacts averaged over all compact-state replicas revealed a pronounced and reproducible interaction network between the *α*C domain and the N-terminal B*β*\* region of the opposing fibrinogen subunit (Fig. 5). The major interactions between the *α*C domain and the B*β* chain occur in the region of the *α*C domain between residues 550 and 577 and in the B*β* chain between residues 1 and 20. Here, the identified contacts involve multiple physicochemical interaction types. Prominent interactions included polar contacts between A*α*576 and B*β*6, aromatic contacts involving A*α*560 and B*β*10–11, and interactions between A*α*551 and B*β*11. Additional charged and polar interactions were identified between A*α*554 and B*β*7, and between A*α*558–559 and B*β*\*20 (Fig. 5). The hairpin-associated region of the *α*C domain also contributed to the compact-state interface. Persistent contacts included interactions between A*α*460–461 and B*β*4, as well as hydrophobic association involving A*α*423 and B*β*3. The observed interaction network therefore extends across several *α*C-domain segments and multiple residues within and adjacent to FpB. Previous biochemical investigations have demonstrated interactions between the *α*C domains and the central E region, particularly involving FpB-associated segments. ^4–6^ The present simulations provide a residue-resolved structural interpretation of these observations and suggest that compact-state stabilization involves a heterogeneous interaction network. The coexistence of charged, aromatic, and polar interactions may also explain why modulation of individual contacts does not necessarily induce complete dissociation of the *α*C domain. This molecular interaction network provides a structural reference for investigating how distinct physicochemical environments influence the conformational accessibility of the *α*C region.

**Fig. 5.**
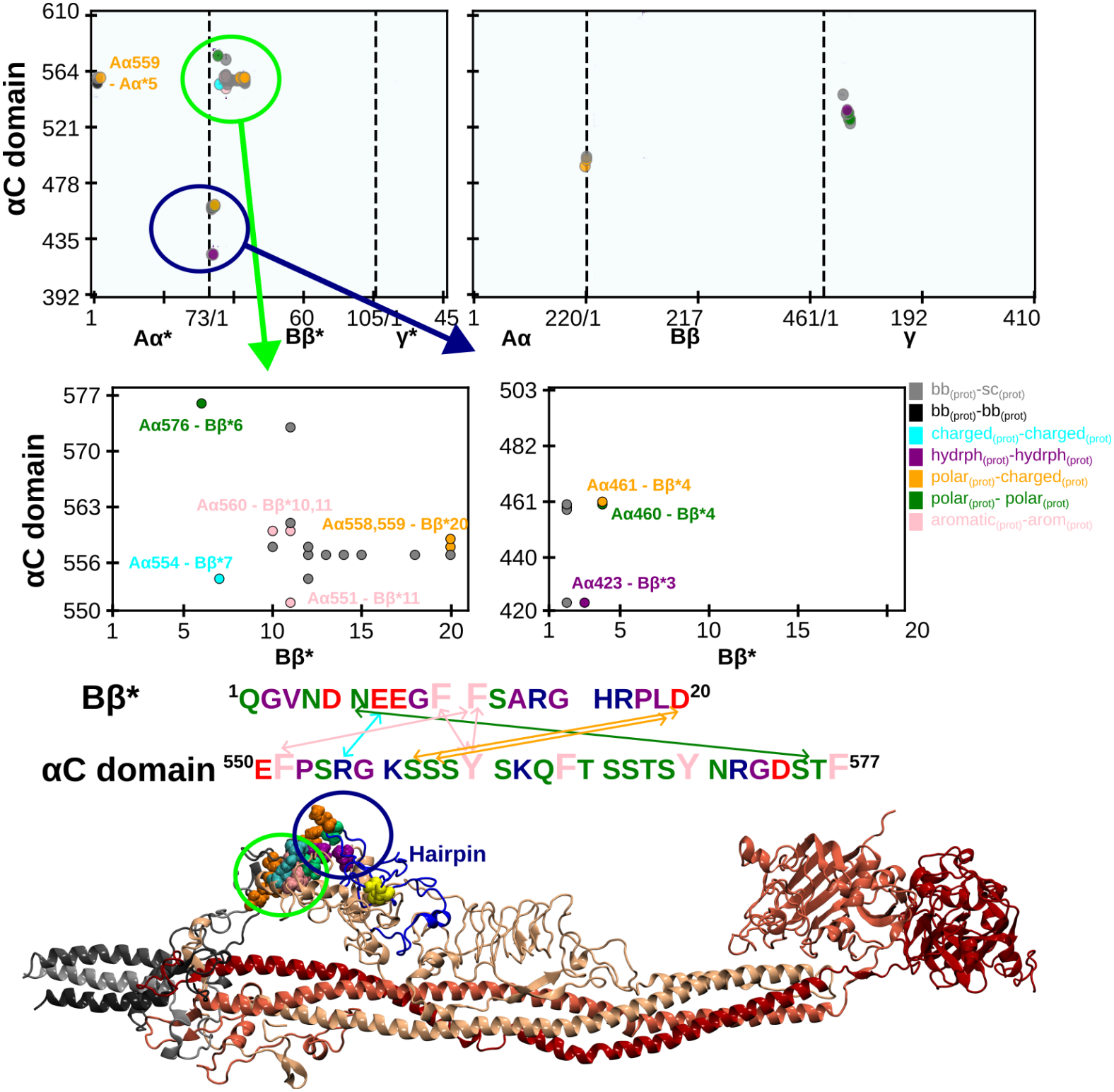
Molecular interaction network stabilizing the compact state. Contact map of interactions between the *α*C domain (residues 392–610) and (left) the symmetric monomer (A*α*\*, B*β*\*, *γ*\*) and (right) the non-symmetric monomer (A*α*, B*β, γ*) from the compact-state replica simulations of Fig. 4. Residues within 5 Å of the *α*C domain and involved in interactions for more than 50% of the simulation time are highlighted. Colors indicate the interaction type: backbone–backbone (black), backbone–side chain (gray), and side chain–side chain interactions classified as charged (acidic–basic), polar–polar, aromatic, hydrophobic, and polar–charged. The zoomed view of the maps highlights major side-chain interactions, with residues and interaction types colored according to their physicochemical classification. The corresponding sequences below of B*β*\* (residues 1–20) and the *α*C domain (residues 550–577) are colored by amino acid type, with arrows indicating the residues involved in interactions, colored by interaction type. A representative snapshot highlights the major interactions between the *α*C domain and the N-terminal chains, displayed in van der Waals (vdW) representation and colored according to interaction type: blue for hydrogen bonds, red for salt bridges, green for van der Waals, purple for hydrophobic, and pink for aromatic interactions. The hairpin region (residues 425–503) is colored in blue to emphasize its structural role.

### 3.3 pH influence on the conformational states

#### 3.3.1 Acidic conditions facilitate disruption of compact-state interactions

The association between the *α*C domain and the central E region might be sensitive to the protonation states of the participating titratable amino acid residues. To investigate the contribution of electrostatic interactions to compact-state stabilization, representative compact hybrid MD-FG conformations were studied under acidic conditions (Fig. 6). In atomistic simulations, pH effects were represented by assigning protonation states to titratable residues; no additional modifications of the solvent were applied. Comparison of the assigned protonation states under physiological conditions (adjusted to pH = 7) and acidic conditions (adjusted to pH = 3) revealed extensive protonation of acidic residues and increased protonation of histidine residues at low pH. These changes resulted in a pronounced redistribution of the molecular electrostatic potential (Fig. S3) representative of the DLS experiments under acidic conditions at pH = 5.

**Fig. 6.**
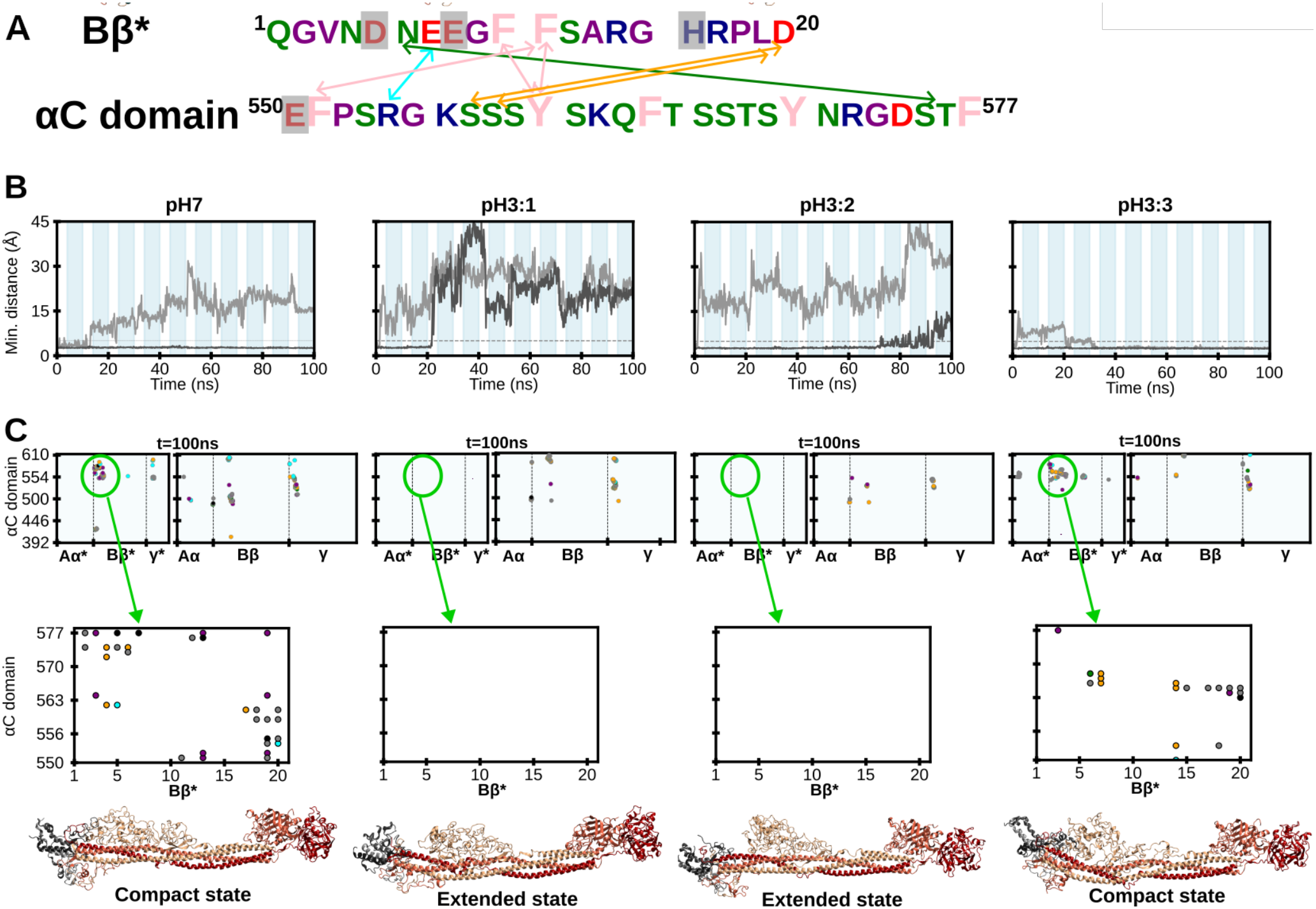
Modulation of intramolecular interactions at acidic pH. (A) Sequence-based contacts of the B*β* chain (residues 1–20) and the *α*C domain (residues 550–577) are shown in single-letter amino acid code. The coloring scheme represents the respective side-chain properties (acidic (red), basic (blue), polar (green), aromatic (rose), and nonpolar (violet)). Arrows indicate intramolecular interactions present in the compact conformation, while amino acids undergoing changes in protonation state at pH 3 are highlighted as gray cubes. (B) Minimum distances between the *α*C domain and the N-terminal residues of the A*α*\* and B*β*\* chains from quenched annealing simulations at pH 7 and pH 3 (three replicas each). Cooling cycles are highlighted in blue and heating cycles in white. (C) Contact maps showing interactions between the *α*C domain and the six chains of fibrinogen at *t* = 100 ns. The zoomed view highlights major side-chain interactions between the *α*C domain and the FpB chain. A representative snapshot at *t* = 100 ns illustrates the final conformation.

Conventional molecular dynamics simulations did not capture a complete transition from the compact to the extended state under acidic conditions. This observation suggests that dissociation of the *α*C domain involves conformational barriers that are not readily overcome within the investigated simulation timescales. Quenched annealing simulations were therefore employed to explore alternative conformational arrangements. In two of the three acidic-condition replicas, a pronounced increase in the distances between the *α*C domain and the N-terminal regions A*α* * and B*β* * was observed (Fig. 6B). Analysis of the resulting structures revealed the disruption of persistent compact-state contacts and increased conformational accessibility of the N-terminal regions (Fig. 6C). These observations support the hypothesis that protonation-dependent modulation of the intramolecular interaction network can facilitate dissociation of the *α*C-domain. However, because the conformational transitions were observed during non-equilibrium annealing simulations, the results do not establish spontaneous transition rates or equilibrium populations under acidic conditions. Rather, they demonstrate that disruption of the compact-state interaction network provides an accessible structural route towards extended fibrinogen conformations.

#### 3.3.2 Hydrodynamic properties and conformational accessibility of fibrinogen

To relate the molecular conformations identified in the simulations to the experimentally accessible solution properties, the hydrodynamic radius (*R*_*H*_) of fibrinogen was determined by dynamic light scattering under different ionic and pH conditions and compared with the hydrodynamic properties calculated from representative molecular configurations (Table 1). At pH 7.4 and a fibrinogen concentration of 0.5 mg mL-1^-1^, the experimentally determined hydrodynamic radii were similar in the sodium chloride and sodium phosphate solutions, which were 14.21 *±* 0.13 nm and 14.49 *±* 0.46 nm, respectively. These values are consistent with the hydrodynamic dimensions of fibrinogen previously reported in aqueous solution. ^17,47^ Increasing fibrinogen concentration to 1 mg/mL resulted in a salt-dependent response. Although the hydrodynamic radius remained within a comparable range in NaCl solution (13.51 *±* 0.36 nm), it increased to 17.04 *±* 0.48 nm in sodium phosphate solution. This concentration-dependent increase suggests that phosphate modifies the hydrodynamic behavior of fibrinogen in solution.

**Table 1.**
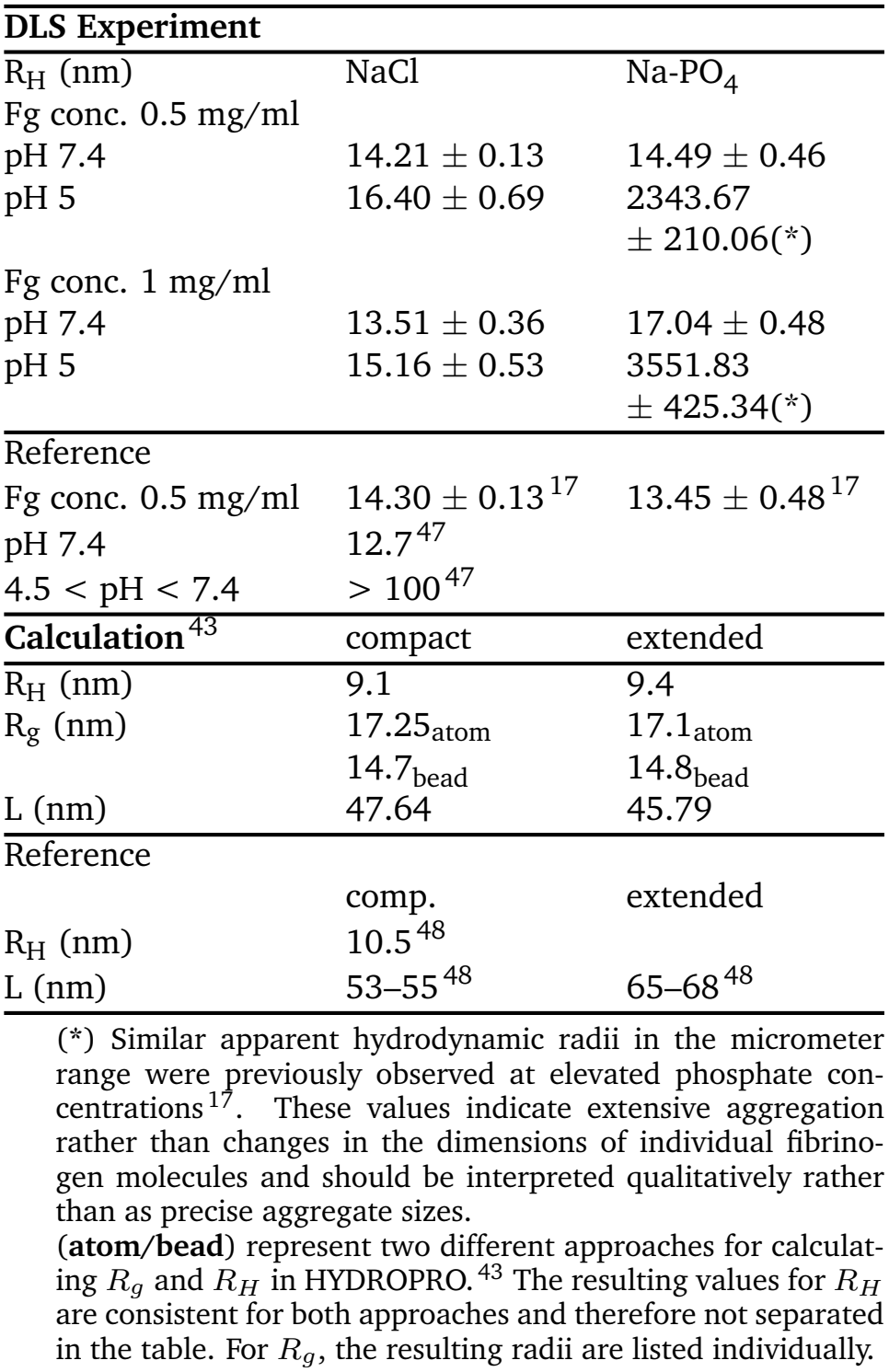
Geometrical values of fibrinogen estimated from DLS measurements (hydrodynamic radius *R*_*H*_) in 150 mM salt solutions, and corresponding HYDROPRO estimates of *R*_*H*_ and *R*_*g*_ based on representative structures from classical molecular dynamics simulations in the respective ionic environments.

| **DLS Experiment** |  |  |
|---|---|---|
| R<sub>H</sub> (nm) | NaCl | Na-PO<sub>4</sub> |
| Fg conc. 0.5 mg/ml |  |  |
| pH 7.4 | 14.21 ± 0.13 | 14.49 ± 0.46 |
| pH 5 | 16.40 ± 0.69 | 2343.67 ± 210.06(*) |
| Fg conc. 1 mg/ml |  |  |
| pH 7.4 | 13.51 ± 0.36 | 17.04 ± 0.48 |
| pH 5 | 15.16 ± 0.53 | 3551.83 ± 425.34(*) |
| Reference |  |  |
| Fg conc. 0.5 mg/ml | 14.30 ± 0.13<sup>17</sup> | 13.45 ± 0.48<sup>17</sup> |
| pH 7.4 | 12.7<sup>47</sup> |  |
| 4.5 < pH < 7.4 | > 100<sup>47</sup> |  |
| **Calculation**<sup>43</sup> | compact | extended |
| R<sub>H</sub> (nm) | 9.1 | 9.4 |
| R<sub>g</sub> (nm) | 17.25<sub>atom</sub> | 17.1<sub>atom</sub> |
|  | 14.7<sub>bead</sub> | 14.8<sub>bead</sub> |
| L (nm) | 47.64 | 45.79 |
| Reference |  |  |
|  | comp. | extended |
| R<sub>H</sub> (nm) | 10.5<sup>48</sup> |  |
| L (nm) | 53–55<sup>48</sup> | 65–68<sup>48</sup> |

(\*) Similar apparent hydrodynamic radii in the micrometer range were previously observed at elevated phosphate concentrations<sup>17</sup>. These values indicate extensive aggregation rather than changes in the dimensions of individual fibrinogen molecules and should be interpreted qualitatively rather than as precise aggregate sizes.

However, the observed change cannot be unambiguously attributed to an intramolecular conformational transition because altered protein hydration and the formation of small intermolecular assemblies may also contribute to the apparent hydrodynamic radius. A substantially more pronounced salt-dependent response was observed at pH 5. While the hydrodynamic radii in NaCl solutions increased only moderately, sodium phosphate solutions exhibited apparent hydrodynamic radii in the micrometer range. These values clearly exceed the dimensions of individual fibrino-(**atom/bead**) represent two different approaches for calculating *R*_*g*_ and *R*_*H*_ in HYDROPRO. ^43^ The resulting values for *R*_*H*_ are consistent for both approaches and therefore not separated in the table. For *R*_*g*_ , the resulting radii are listed individually. gen molecules and indicate the formation of large supramolecular aggregates. To assess the contribution of *α*C-domain rearrangements to overall molecular dimensions, the hydrodynamic properties were calculated using HYDROPRO for representative compact and extended fibrinogen configurations. The calculated hydrodynamic radii were 9.1 and 9.4 nm, respectively, while the corresponding radii of gyration were 17.25 and 17.1 nm (Table 1). Despite the pronounced differences in intramolecular interactions associated with *α*C, the calculated hydrodynamic properties of the two configurations remained remarkably similar. The overall molecular lengths of approximately 46–48 nm also did not exhibit a substantial increase after dissociation of the *α*C-domain. However, previous structural considerations suggested that extension of the *α*C regions could increase the overall molecular length of fibrinogen from approximately 53–55 nm to 65–68 nm. ^48^ In the present simulations, dissociation of the *α*C domain from the central E region was not accompanied by complete extension of the *α*C connector. Additional interactions between the *α*C connector and the coiled-coil region persisted under the investigated conditions, thus limiting changes in the overall molecular dimensions. These observations highlight an important distinction between local conformational accessibility and global molecular extension. Dissociation of the *α*C domain from the N-terminal chain regions can substantially alter the accessibility of molecular interaction sites without necessarily inducing a measurable increase in the hydrodynamic radius of an individual fibrinogen molecule. The systematically larger experimental hydrodynamic radii compared with the calculated values may reflect contributions from protein hydration, conformational heterogeneity, and intermolecular interactions that are not fully represented by individual structural configurations.

Consequently, the experimentally observed salt-dependent changes in hydrodynamic behavior are unlikely to originate exclusively from the compact-to-extended transition defined by the present molecular descriptors.

Rather, they suggest that the interfacial properties of ions and the intermolecular association need to be considered alongside intramolecular conformational rearrangements.

### 3.4 Ion-specific organization of the fibrinogen–solution interface

To investigate how distinct ionic environments influence the physicochemical properties of fibrinogen, we analysed the organisation of ions and water at the surface of the full MD-FG model. Representative molecular configurations of extended fibrinogen after simulations in sodium chloride and sodium phosphate solutions are shown in Fig. 7. Both ionic environments exhibited pronounced differences in the spatial distribution of protein-associated ions and immobilized water molecules. In NaCl solution, persistent ion association predominantly involved sodium ions located near the established calcium-binding regions of the globular D domains. Chloride ions exhibited a relatively limited persistent association with the fibrinogen surface. These observations are consistent with our previous investigations of ion-specific adsorption in the fibrinogen D domain ^20^ and with the hybrid MD-FG model. ^21^ In contrast, sodium phosphate solutions exhibited a pronounced association of phosphate ions in multiple fibrinogen regions. In particular, dihydrogen phosphate ions (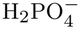 ; DHP) accumulated near the *α*C domains, the *α* C connectors, and the N-terminal chain segments, in addition to the globular D domains. The spatial distribution of protein-associated water molecules further illustrates that the fibrinogen–solution interface cannot be described exclusively in terms of direct ion–protein interactions.

**Fig. 7.**
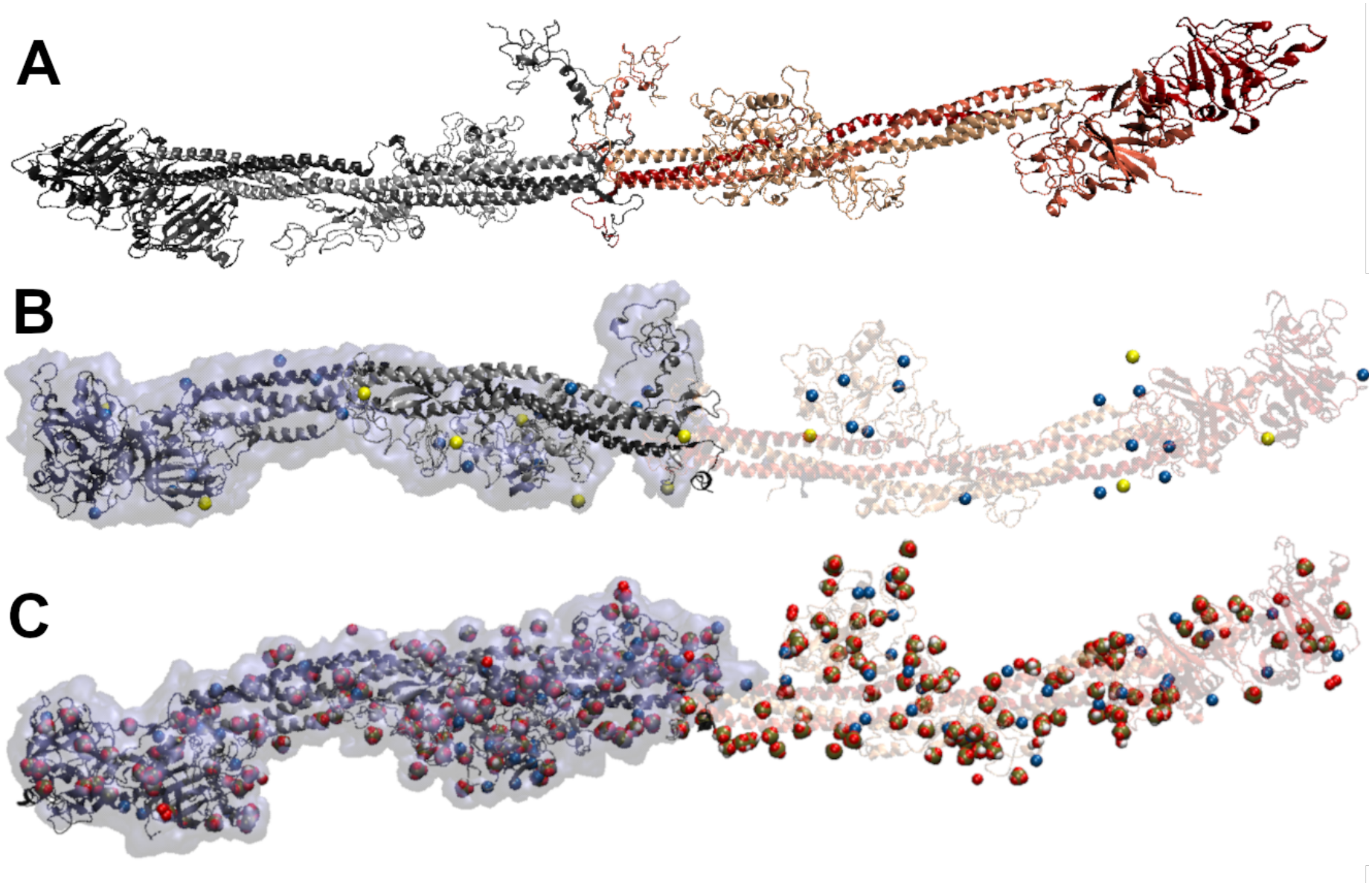
Immobilization at the full MD-FG surface. Molecular snapshots of the full MD-FG model after a 100 ns molecular dynamics simulation in an extended configuration. (A) Bare protein structure. (B) Immobilized sodium (blue) and chloride (yellow) ions shown as vdW spheres. (C) Immobilized sodium (blue) and phosphate ions (phosphorus, green; oxygen, red; hydrogen, white) shown as vdW spheres. One symmetric subunit in (B) and (C) highlights protein-immobilized water molecules as well as immobilized ions.

Rather, the interfacial environment comprises a heterogeneous network of protein-associated ions and water molecules whose organization depends on the surrounding ionic composition. The full-length fibrinogen model thus extends our previous observations of the organization of the Stern-layer of ions in the D domain to additional molecular regions relevant to fibrinogen self-assembly ^21^. In particular, preferential association of phosphate with flexible *α*C regions and N-terminal chain segments suggests that these regions represent additional molecular interfaces through which the ionic environment may influence fibrinogen association. These findings provide a molecular basis for assessing whether differences in interfacial composition are also reflected in experimentally determined elemental ratios of fibrinogen-based materials.

#### 3.4.1 Experimental assessment of ion association and interfacial composition

To complement the molecular analysis of the fibrinogen–solution interface, energy-dispersive X-ray spectroscopy (EDS) was employed to investigate the elemental composition of fibrinogen materials prepared under different ionic conditions. Experimentally determined elemental ratios were compared with the theoretical composition derived from the fibrinogen amino acid sequences and with the composition of the full MD-FG model, including immobilized ions and water molecules identified in the simulations (Table 2). The sequence-based elemental composition of fibrinogen yielded a C:O ratio of 2.75 and an O:N ratio of 1.23. Both ratios differed substantially from the experimentally determined values, indicating that the elemental composition of the resulting materials cannot be described solely by the protein sequence. In NaCl-containing systems, EDS measurements yielded a C:O ratio of 1.22 *±* 0.09 and an O:N ratio of 2.62 *±* 0.32. In sodium phosphate-containing systems, the C:O ratio decreased further to 0.84 *±* 0.07, whereas the O:N ratio increased to 3.27 *±* 0.24. The lower C:O and higher O:N ratios observed in phosphate-containing materials indicate a more oxygen-rich composition compared to the corresponding NaCl-containing materials. A comparable trend emerged from the molecular dynamics simulations when immobilized ions and water molecules were included in the calculated elemental composition. The calculated C:O ratio decreased from 1.11 in the NaCl solution to 0.86 in the sodium phosphate solution, while the O:N ratio increased from 3.07 to 3.93. In particular, the calculated C:O ratios were considerably closer to the experimentally determined values than the ratio derived exclusively from the fibrinogen sequence. The inclusion of protein-associated ions and water therefore provides a more realistic representation of the elemental composition observed experimentally. The contribution of phosphate association is further reflected in the P:N ratio. Experimentally, a P:N ratio of 0.09 was obtained for phosphate-containing fibrinogen materials, compared to a calculated value of 0.05 based on immobilized phosphate ions. Both the experimental and computational results indicate a substantial contribution of phosphate to the composition of the fibrinogen-associated environment.

**Table 2.** Elemental ratios from EDS measurements and molecular dynamics simulations. (EDS) Fibrinogen (2.5 mg*/*mL) was assembled on plasma-cleaned glass slides using solutions containing 150 mM NaCl or Na(PO_4_), followed by drying, crosslinking, and washing. Atomic concentrations were obtained from SEM–EDS analysis in low-vacuum mode and are given in atomic percent (at%) for [N] and as normalized ratios to [N] for all other elements (*). Normalized ratios represent the average of five different positions per sample. (MD) Elemental ratios were calculated from the sum of the elements comprising the bare protein, immobilized sodium and chloride/phosphate ions, and water immobilized by the protein or by the immobilized ions. Ions_imm_ and water_imm_ were identified within the first peak of the density distribution surrounding the protein, using cutoff values of 3.5 Å for water, sodium, and chloride and 5 Å for phosphate ions. ^20,21^

| EDS Experiment | Sample | C:O ratio | O:N ratio | C:N ratio | P:N ratio | Na:N ratio |
|---|---|---|---|---|---|---|
|  | 2.5Fg, 150mM NaCl | 1.22 ± 0.09 | 2.62 ± 0.32 | 2.34<sup>17</sup> | – | 0.03<sup>17</sup> |
|  | 2.5Fg, 150 mM Na(PO<sub>4</sub>) | 0.84 ± 0.07 | 3.27 ± 0.24 | 2.26<sup>17</sup> | 0.09<sup>20</sup> | 0.22<sup>17</sup> |
| Sequence based calc. | FGA/FGB/FGG (Uniprot)<sup>49</sup> | 2.75 | 1.23 | 3.39 | – | – |
| MD Simulation | Fg + Ion<sub>imm.</sub> + H<sub>2</sub>O<sub>imm.</sub> |  |  |  |  |  |
|  | NaCl | 1.11 | 3.07 | 3.39 | – | 0.01 |
|  | Na(PO<sub>4</sub>) | 0.86 | 3.93 | 3.39 | 0.05 | 0.02 |

Similarly, the Na:N ratio was higher in phosphate-containing systems than in NaCl-containing systems in both experimental and computational analysis. However, the experimentally determined sodium content exceeded the values calculated from persistently associated sodium ions. These quantitative differences are not unexpected, given the fundamentally different environments probed by the two approaches. Whereas the simulations describe persistently associated ions and water molecules at the surface of an individual fibrinogen molecule in an aqueous solution, EDS probes the elemental composition of dried, supramolecular fibrinogen materials. The experimental composition may therefore include contributions from residual salts, ions retained between neighboring fibrinogen molecules, and structural rearrangements occurring during drying and assembly. In addition, the quantitative determination of light elements by EDS introduces uncertainties that need to be considered when comparing absolute elemental ratios. Despite these limitations, the agreement in the salt-dependent trends supports the molecular picture of distinct fibrinogen-associated environments in the NaCl and sodium phosphate systems. In particular, the combined experimental and computational results suggest that phosphate-containing environments promote the formation of an oxygen-rich, ion-associated interface. Such an interface may modify local electrostatic interactions, protein hydration, and the physicochemical properties of molecular regions involved in fibrinogen self-assembly.

### 3.5 Ion-specific modulation of compact-state interactions

The full MD-FG model enables investigation of how the ion-specific interfacial environments described above influence the intramolecular interaction network stabilizing compact fibrinogen conformations. Simulations initiated from compact configurations revealed persistent association of both *α*C domains with the opposing N-terminal chain regions in NaCl and sodium phosphate solutions (Fig. 8 and Fig. 9). The corresponding contact maps exhibited interaction patterns consistent with those previously identified using the hybrid MD-FG model, ^21^ supporting the structural relevance of the compact-state interface within the complete fibrinogen molecule. Despite the similar conformational stability observed in both ionic environments, pronounced differences were identified in the associated ion distributions. In NaCl solution, persistent sodium association occurred predominantly near the established calcium-binding regions of the D domains (Fig. 8). Only limited persistent ion association was observed in the vicinity of the *α*C–N-terminal interaction interface.

**Fig. 8.**
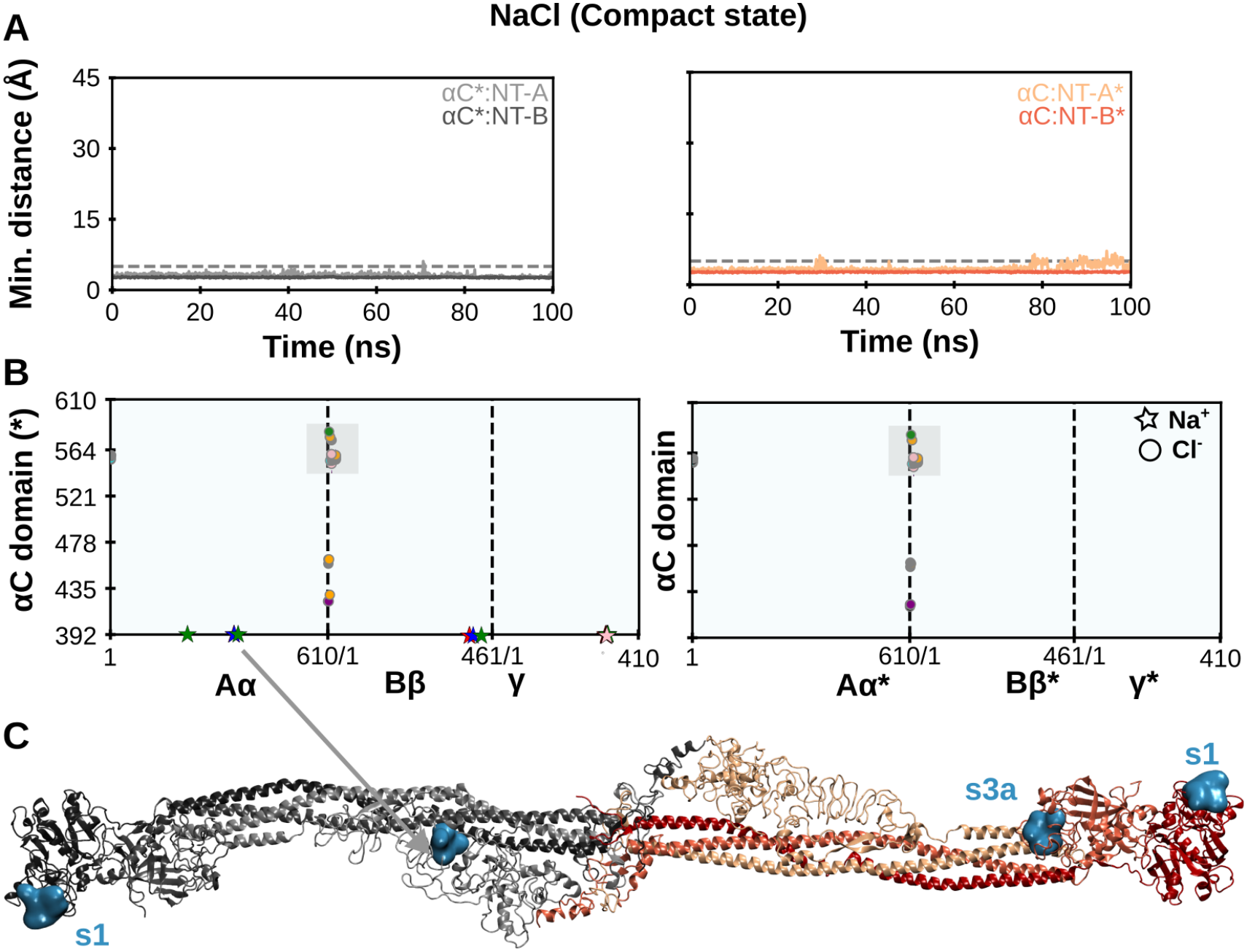
Ion adsorption and conformational stability of the full MD-FG model in high NaCl salt conditions starting from the compact-state configuration. (A) Minimum distances between the *α*C domains and the N-terminal residues of the opposite chains over the entire simulation time. (B) Contact maps between the *α*C domain and the *α*-, *β*-, and *γ*-chains of the respective mirrored symmetric unit of fibrinogen. Interaction regions are highlighted in gray. The ion-binding sites are projected onto the axis of the contact maps at their corresponding sequence positions. Symbols represent the different ionic species: Na^+^ (stars), MHP phosphorus atoms (diamond), and DHP phosphorus atoms (crosses). The coloring scheme represents the side-chain properties of the bound amino acids, introduced in Fig. 5. A zoomed view of the physiological interaction region is shown below, highlighting ion binding. (C) Molecular snapshot showing ion-binding regions on the protein surface: Na^+^ in blue; no chloride ions were observed. Sodium ions immobilized at calcium-binding sites are labeled with S1 and S3 in analogy to Malisetty et al. ^20^

**Fig. 9.**
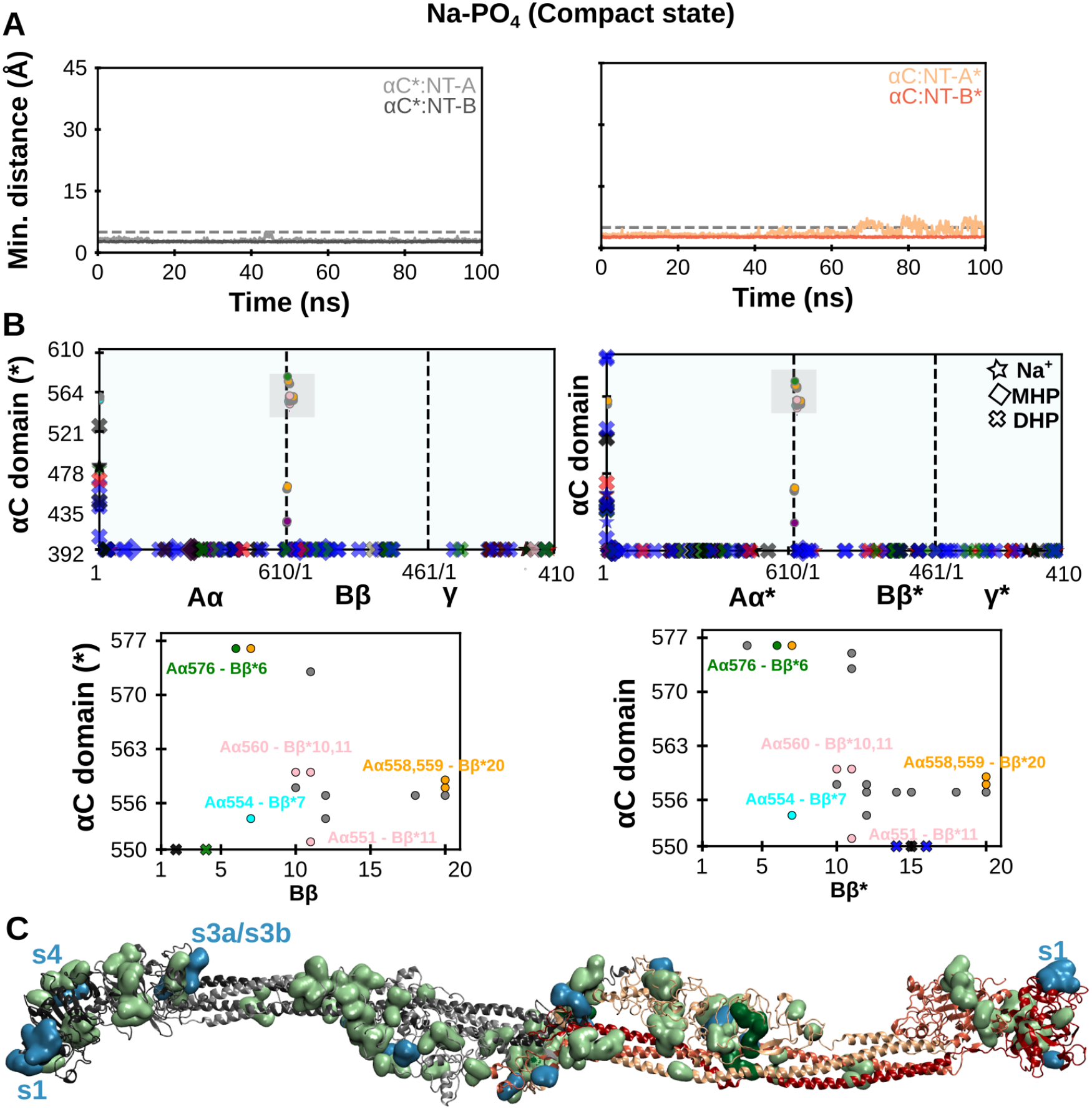
Ion adsorption and conformational stability of the full MD-FG model in high sodium phosphate salt conditions starting from the compact-state configuration. (A) Minimum distances between the *α*C domains and the N-terminal residues of the opposite chains over the entire simulation time. (B) Contact maps between the *α*C domain and the *α*-, *β*-, and *γ*-chains of the respective mirrored symmetric unit of fibrinogen. Interaction regions are highlighted in gray. The ion-binding sites are projected onto the axis of the contact maps at their corresponding sequence positions. Symbols represent the different ionic species: Na^+^ (stars), MHP phosphorus atoms (diamond), and DHP phosphorus atoms (crosses). The coloring scheme represents the side-chain properties of the bound amino acids, introduced in Fig. 5. A zoomed view of the physiological interaction region is shown below, highlighting ion binding. (C) Molecular snapshot showing ion-binding regions on the protein surface: Na^+^ in blue, MHP in dark green, and DHP in light green. Sodium ions immobilized at calcium-binding sites are labeled with S1–S4.

In contrast, sodium phosphate solutions exhibited a substantial association of phosphate between both two heterotrimeric subunits (Fig. 9). A preferential association of DHP was observed within the *α*C regions, the *α*C connectors and the N-terminal chain segments, as well as near the globular D domains. Within the compact-state interaction interface, the association of phosphate was particularly evident near the N-terminal B*β* regions, whereas the interacting surfaces of the *α*C domains exhibited comparatively restricted accessibility. Comparison with the extended configuration shown in Fig. 7 suggests that phosphate adsorption is not determined solely by the chemical properties of individual amino acid residues but also by their accessibility within the underlying protein conformation.

Consequently, fibrinogen conformation and ion adsorption appear to be mutually dependent: intramolecular association regulates the accessibility of preferential ion association regions, while ion association modifies the local physicochemical environment governing these interactions.

Nevertheless, the persistent association of both two *α*C domains with the N-terminal regions demonstrates that pronounced phosphate adsorption does not necessarily induce complete disruption of the compact-state interaction network. These observations are consistent with our previous investigations of the hybrid MD-FG model ^21^, in which phosphate-containing environments modulated selected contacts associated with *α*C without inducing complete dissociation of the *α* C domain. The combined results therefore suggest that phosphate modifies the molecular environment of assembly-relevant fibrinogen regions rather than acting exclusively as a trigger for a global compact-to-extended conformational transition.

#### 3.5.1 Phosphate partially modulates compact-state interactions without inducing complete *α*C-domain dissociation

To investigate whether the compact-to-extended transition in phosphate-containing environments requires activation comparable to that under acidic conditions, quenched annealing simulations were performed in sodium phosphate solutions using compact hybrid MD-FG starting configurations. Unlike the acidic-condition simulations, none of the three phosphate-containing replicas exhibited a complete transition to the extended state (Fig. S4).

Nevertheless, all three replicas showed increased distances between the *α*C domain and the N-terminal A*α*\* region, indicating partial disruption or rearrangement of this component of the compact-state interaction network. In contrast interactions between the *α*C domain and the N-terminal B*β*\* region remained comparatively stable. These findings indicate that phosphate-containing environments can modulate selected intramolecular interactions without necessarily disrupting the entire compact-state interface. The persistence of contacts associated with *α*C– B*β* is particularly noteworthy given the heterogeneous interaction network identified under physiological conditions. Although the association of phosphate may influence local electrostatic and hydration environments, additional aromatic, polar, and hydrophobic interactions may contribute to maintaining the compact conformation. The distinct responses observed under acidic and phosphate-containing conditions further suggest that different physicochemical stimuli can modulate the regions of common fibrinogen interaction through different molecular mechanisms. Whereas protonation changes directly alter the charge states of interacting residues, phosphate association modifies the local ionic environment without requiring changes in the underlying protein protonation state. The absence of complete dissociation of the *α*C-domain under phosphate-containing conditions, even during quenched annealing simulations, suggests that preferential ion adsorption alone is insufficient to disrupt the entire compact-state interaction network within the investigated model and simulation timescales. Instead, conformational rearrangements may require the concerted reorganization of multiple intramolecular contacts.

### 3.6 Asymmetric intermediate conformations in full-length fibrinogen

To investigate the conformational accessibility of alternative states and the potential interplay between the two *α*C regions, three independent 200 ns simulations were initiated from extended full MD-FG configurations for each ionic environment. Under NaCl conditions, two replicas sampled asymmetric intermediate conformations characterized by association of one *α*C domain with the opposing N-terminal chain regions, while the second *α*C domain remained extended (Fig. 10). In one replica, this intermediate configuration was transient and was followed by renewed dissociation. In the second replica, the asymmetric configuration persisted throughout the remaining simulation time, whereas the third replica remained predominantly extended. Under sodium phosphate conditions, one replica transitioned from the extended configuration to a compact state that involved both two *α*C domains (Fig. 11). This configuration was established after approximately 80 ns and persisted until the end of the simulation. The second replica remained extended, whereas the third replica adopted an asymmetric intermediate configuration. The corresponding molecular contact maps revealed different patterns of intramolecular association and ion adsorption, reflecting the different conformational arrangements sampled by the two *α*C regions.

**Fig. 10.**
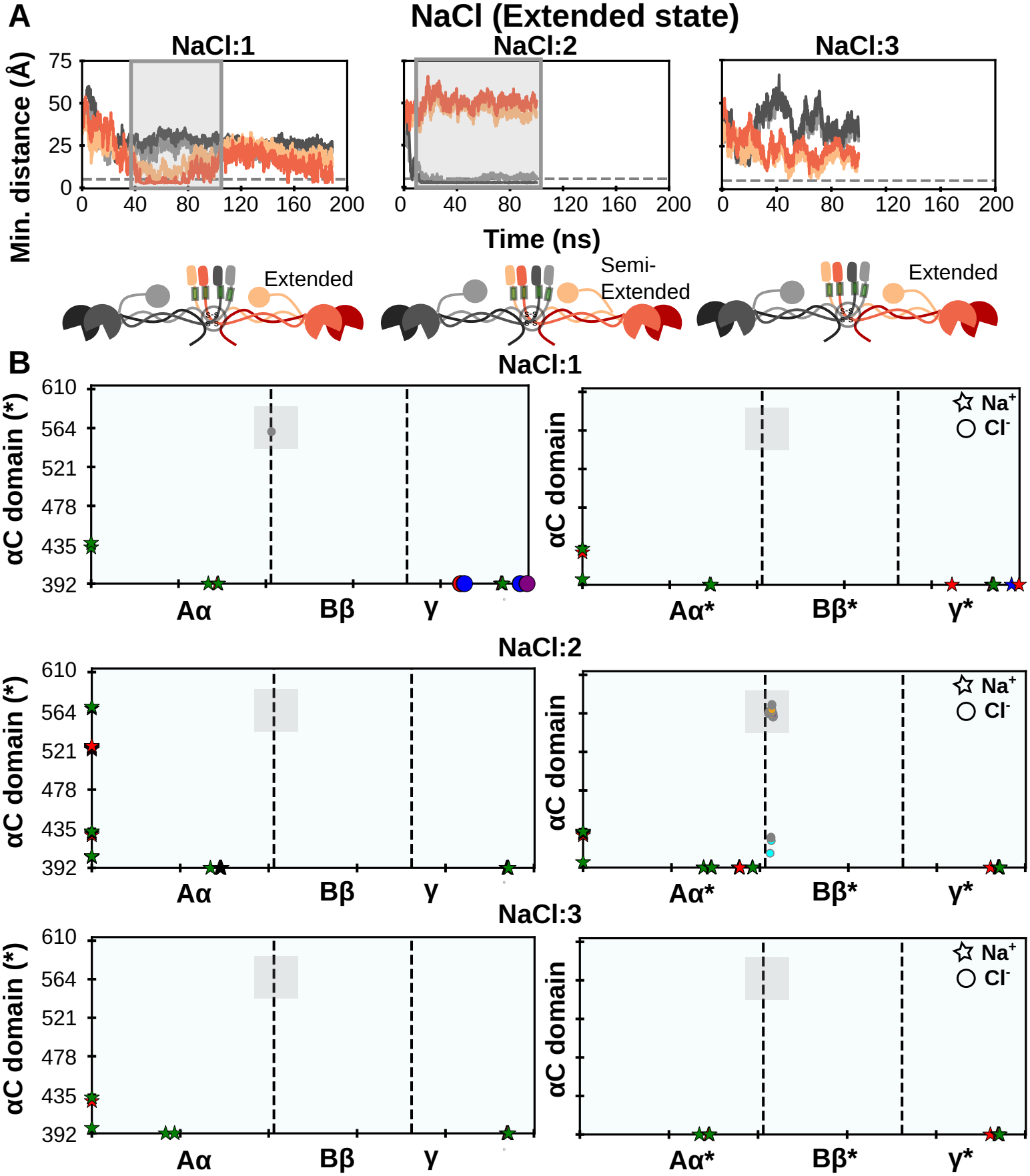
Conformational dynamics in NaCl environments with extended starting configurations. (A) Minimum distances between the *α*C domain and the N-terminal residues over simulation time for three replicas. (B) Contact maps between the *α*C domain and the *α*-, *β*-, and *γ*-chains of the respective mirrored symmetric unit of fibrinogen. Interaction regions are highlighted in gray. The ion-binding sites are projected onto the axis of the contact maps at their corresponding sequence positions. Symbols represent the different ionic species: Na^+^ (stars), MHP phosphorus atoms (diamond), and DHP phosphorus atoms (crosses). The coloring scheme represents the side-chain properties of the bound amino acids, introduced in Fig. 5.

**Fig. 11.**
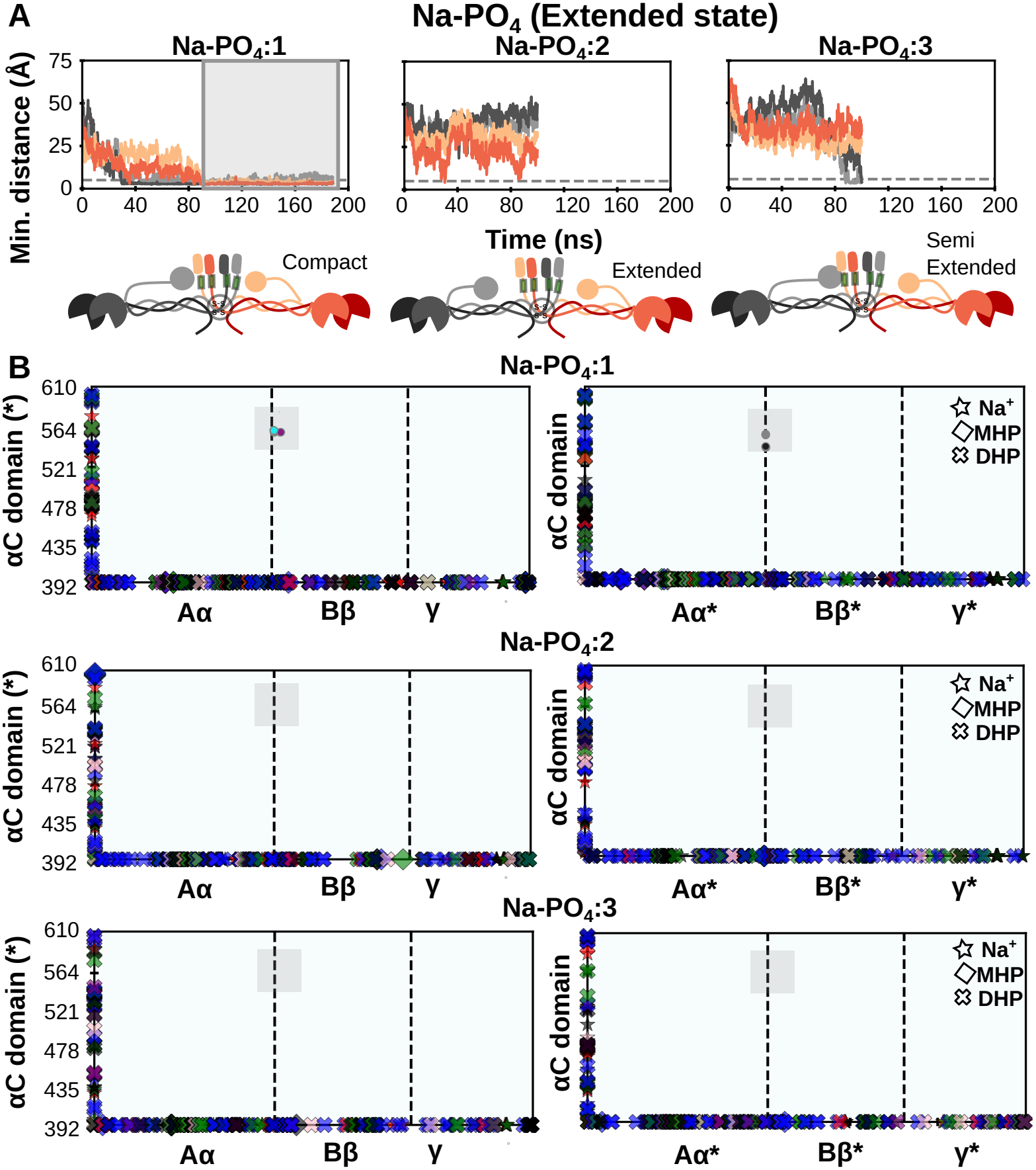
Conformational dynamics in sodium phosphate environments with extended starting configurations. (A) Minimum distances between the *α*C domain and the N-terminal residues over simulation time for three replicas. (B) Contact maps between the *α*C domain and the *α*-, *β*-, and *γ*-chains of the respective mirrored symmetric unit of fibrinogen. Interaction regions are highlighted in gray. The ion-binding sites are projected onto the axis of the contact maps at their corresponding sequence positions. Symbols represent the different ionic species: Na^+^ (stars), MHP phosphorus atoms (diamond), and DHP phosphorus atoms (crosses). The coloring scheme represents the side-chain properties of the bound amino acids, introduced in Fig. 5.

In particular, a pronounced association of phosphate occurred near the molecular regions involved in the formation of compact-state contacts. The accessibility of these ion-association regions varied depending on whether the corresponding *α*C domain was associated with or dissociated from the central E region. The observation of asymmetric intermediate configurations in both ionic environments demonstrates that fibrinogen conformational dynamics cannot be adequately described by a simple two-state model comprising exclusively compact and extended conformations. Instead, the two *α*C domains can be merged and dissociated partially independently, giving rise to molecular configurations with different degrees of conformational accessibility. Importantly, the investigated trajectories do not establish preferential equilibrium populations for either ionic environment. Indeed, the formation of a compact configuration in one replica containing phosphate illustrates that pronounced phosphate adsorption is compatible with persistent intramolecular *α*C-associated interactions. Together with the hydrodynamic calculations presented in Section 3.3, these observations suggest that fibrinogen may access a range of molecular interaction states without undergoing substantial changes in its overall dimensions. The asymmetric intermediate configurations are particularly relevant in this context, as they demonstrate that a single fibrinogen molecule can simultaneously exhibit distinct local conformational and interfacial environments despite its symmetric molecular architecture.

### 3.7 Interplay between ion-specific interfacial organization and fibrinogen conformational dynamics

The present experimental and computational findings highlight the close relationship between intramolecular interactions, conformational accessibility, and the organization of ions and water at the fibrinogen–solution interface. Rather than describing fibrinogen in terms of two discrete compact and extended states, the full-length molecular model reveals a heterogeneous range of conformations involving distinct arrangements of the *α*C domains, *α*C connectors, and N-terminal chain regions.

An important finding is that local conformational rearrangements can substantially alter the accessibility of molecular interaction sites without necessarily changing the overall molecular dimensions. The asymmetric intermediate configurations further demonstrate that the two *α*C domains can undergo partially independent rearrangements, leading to structurally and chemically heterogeneous molecular interfaces. Consequently, global structural descriptors, such as the hydrodynamic radius, provide only limited information about the underlying intramolecular organization. Therefore, the salt- and concentration-dependent changes in hydrodynamic behavior observed experimentally cannot be attributed exclusively to rearrangements of the *α*C-domain, but may also reflect differences in protein hydration and intermolecular association.

The molecular simulations further indicate that the association of ions with fibrinogen depends not only on the chemical properties of individual amino acid residues but also on their accessibility within the underlying protein conformation. In contrast, preferential ion association can modify the local physicochemical environment of residues involved in persistent intramolecular contacts. The combined EDS and molecular dynamics analysis provides complementary evidence for distinct protein-associated environments in NaCl and sodium phosphate systems, although the experimental and computational approaches probe different physical states.

The distinct conformational responses observed under acidic and phosphate-containing conditions further illustrate that intramolecular interactions can be modulated through different molecular mechanisms. Whereas changes in protonation directly alter the charge states of interacting residues, preferential phosphate association modifies their local ionic and hydration environments. The persistence of selected contacts associated with *α*C despite the pronounced phosphate adsorption suggests that the conformational response of fibrinogen is governed by a heterogeneous network of interactions rather than individual electrostatic contacts alone.

Together, the present findings identify three interconnected aspects of fibrinogen conformational dynamics:

- Local conformational rearrangements regulate the accessibility of molecular interaction regions without necessarily inducing global structural changes.
- The spatial organization of protein-associated ions and water depends on both the ionic environment and the underlying protein conformation.
- In turn, ion-specific interfacial organization can modulate selected intramolecular interactions without necessarily inducing a complete conformational transition.

These observations suggest a reciprocal relationship between the fibrinogen conformation and its local physicochemical environment. Although the implications of this relationship for intermolecular association remain to be established, the reconstructed full-length fibrinogen model provides a structural platform for future investigations of how environmentally induced changes in molecular accessibility and interfacial properties influence protein–protein interactions.

## 4 Conclusions

In this study, we combined template-assisted AlphaFold2 structure prediction, atomistic molecular dynamics simulations, dynamic light scattering, and elemental analysis to investigate the relationship between fibrinogen conformational dynamics and ion-specific interfacial organization.

Reconstruction of the complete six-chain fibrinogen molecule enabled a residue-resolved characterization of the intramolecular interaction network connecting both *α*C regions with the central N-terminal chain segments. The identification of compact, extended, and asymmetric intermediate configurations highlights the conformational heterogeneity of fibrinogen. Hydrodynamic calculations also revealed that local dissociation of the *α*C-domain and global molecular extension represent distinct structural processes.

The molecular simulations revealed pronounced differences in the spatial organization of protein-associated ions and water molecules in NaCl and sodium phosphate environments. These differences were reflected in the salt-dependent trends of the experimentally determined elemental ratios. Importantly, preferential phosphate adsorption was sensitive to the underlying protein conformation and modulated selected intramolecular contacts without consistently inducing complete dissociation of the *α*C-domain. Comparison with acidic conditions further suggests that distinct physicochemical stimuli can influence common intramolecular interaction regions through different molecular mechanisms.

Together, our findings highlight the reciprocal relationship between fibrinogen conformational dynamics and ion-specific interfacial organization. The molecular response of fibrinogen to its physicochemical environment involves local changes in the interaction networks and conformational accessibility that are not necessarily reflected in global structural descriptors.

The reconstructed full-length atomistic model provides a structural framework for future investigations of environmentally regulated fibrinogen conformations, protein-solution interfaces, and their implications for intermolecular interactions.

## Supporting information

Supplementary Informations

## Author Contributions

**Aparna Sai Malisetty**: protocol development, performance of molecular dynamics simulations, analysis design and programming, writing - original draft. **Antoine Eyram Kwame**: performance of experiments and analysis, writing - original draft. **Bernard Essuman**: performance of simulations, writing - review & editing. **Georgios Kementzidis**: performance of simulations, writing - review & editing. **Miriam Rafailovich**: supervision, interpretation of results, writing - review & editing. **Yuefan Deng**: supervision, interpretation of results, writing - review & editing. **Lucio Colombi Ciacchi**: supervision, interpretation of results, writing - review & editing. **Dorothea Brüggemann**: conceptualization of the experimental study, supervision, interpretation of results, writing - review & editing. **Susan Köppen-Hannemann**: conceptualization of the simulation study, supervision, interpretation of results, writing - original draft.

## Data availability

All simulation data are available in the Zenodo repositories listed below. The entry https://doi.org/10.5281/zenodo.23035417 offers the full protocol of the Alphafold structure prediction and MD simulation protocols, outputs and analysis scripts of the hybrid MD-FG simulations for the simulation of high salt invitro conditions.These simulations are used in order to ensure the statistical relevance of the presented ion locations and effects on the FG conformation without being discussed in that work. The entry https://doi.org/10.5281/zenodo.21490882 provides replica simulations of the full MD-FG model including all MD simulation protocols, outputs and analysis scripts.

## Acknowledgements

DB and AEK thank Biotest AG for providing fibrinogen research material. We also acknowlegde Michael Maas (Advanced Ceramics, University of Bremen) for access to the DLS infrastructure and assistance for the interpretation. ASM, LCC and SKH are grateful for provision of computational resources by the North German Supercomputing Alliance Berlin/Göttingen (HLRN) and Erlangen National High Performance Computing Center (NHR@FAU) of the Friedrich-Alexander-Universität Erlangen-Nürnberg (FAU). All authors acknowlegde funding of the German Research Foundation (DFG) under grant no. 462381005, “SAL-FIB” and grant no. 514140860.

