## Supplementary Informations for "Ion-specific interfacial organisation and conformational dynamics of fibrinogen: insights from full-length atomistic modelling and experiments"

for the Manuscript entitled

[*] *First author, E-mail: malisett@uni-bremen.de,*
*Corresponding author, E-mail: koeppen@uni-bremen.de*

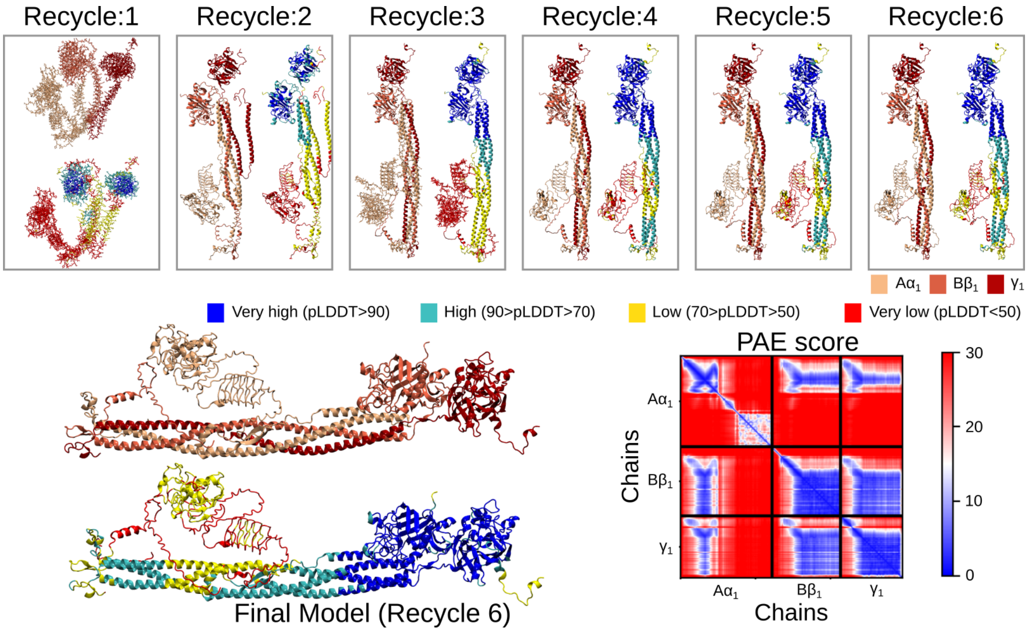


Figure S1: Full monomeric symmetric unit predicted by AlphaFold2 at each recycle. Each structure is colored according to the pLDDT score: blue for scores $> 90$, cyan for $70 <$ score $\leq 90$, yellow for $50 <$ score $\leq 70$, and red for scores $\leq 50$. The PAE contact map of the final model (after six recycles) is shown below, with darker blue indicating PAE values of 0 to 10Å and red indicating 20 to 30Å. The color scale is consistent across all panels.

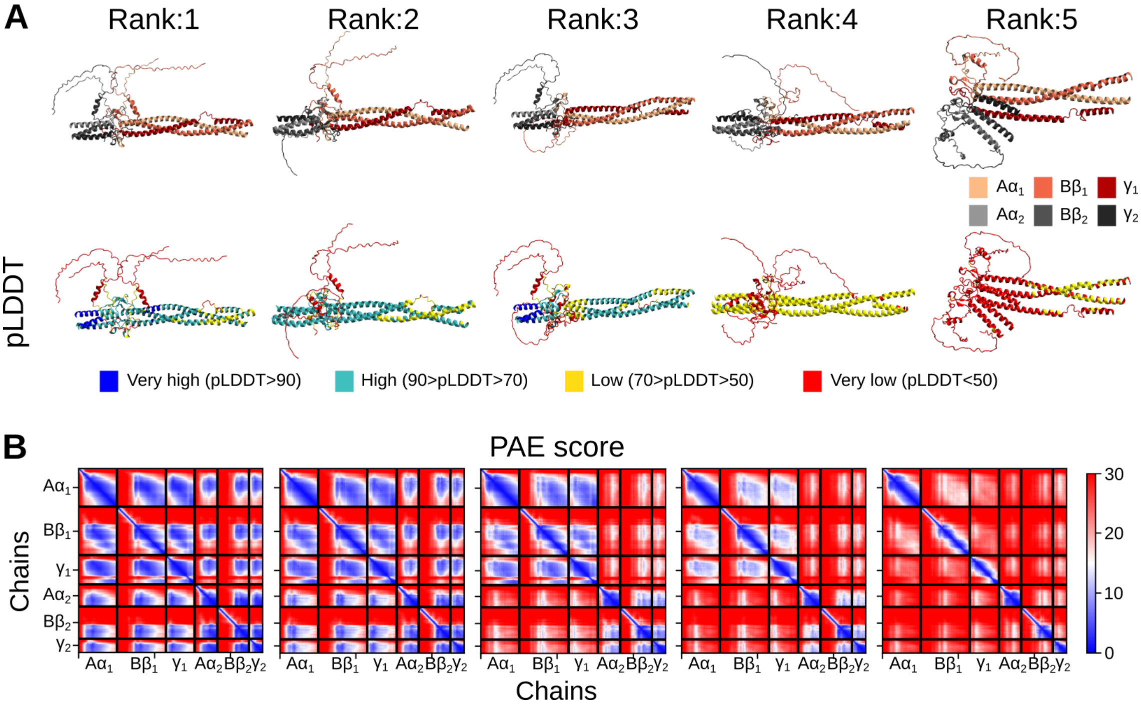


Figure S2: NDSK E-domain predicted by AlphaFold2 at each rank. Each model is colored according to the predicted local distance difference test (pLDDT) score: blue for scores ¿ 90, cyan for 70 ¡ score $\leq 90$, yellow for 50 ¡ score $\leq 70$, and red for scores $\leq 50$. The PAE contact maps for all five rank models (after six recycles) are shown below, with darker blue indicating PAE values of 0 to 10Å and red indicating 20 to 30 Å. The color scale is consistent across all panels.

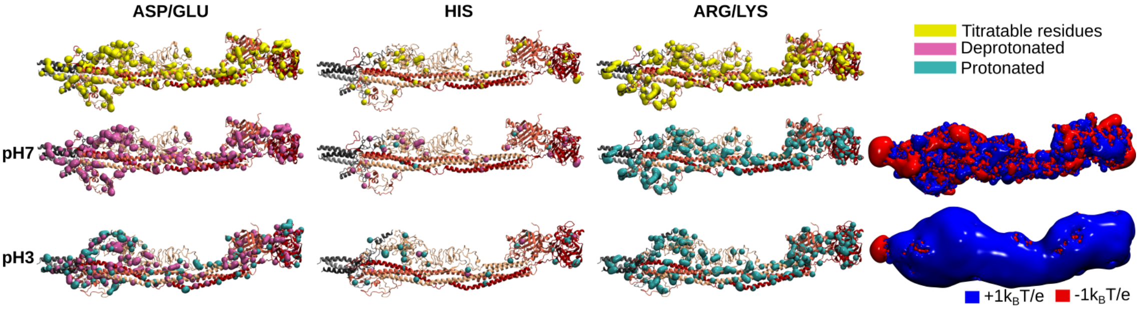


Figure S3: Titrable residues shown in yellow. At pH 7, ASP and GLU residues are predominantly deprotonated (negatively charged), and HIS residues are mostly deprotonated and neutral. At pH 3, the majority of ASP and GLU residues are protonated (neutral), and HIS residues are predominantly protonated and positively charged. ARG and LYS residues remain fully protonated and positively charged at both pH 7 and pH 3. Electrostatic isosurfaces at $\pm$ kBT/e are shown, with blue indicating positive potential and red indicating negative potential. The shift toward a more positive electrostatic potential at pH 3 reflects the protonation of acidic residues.

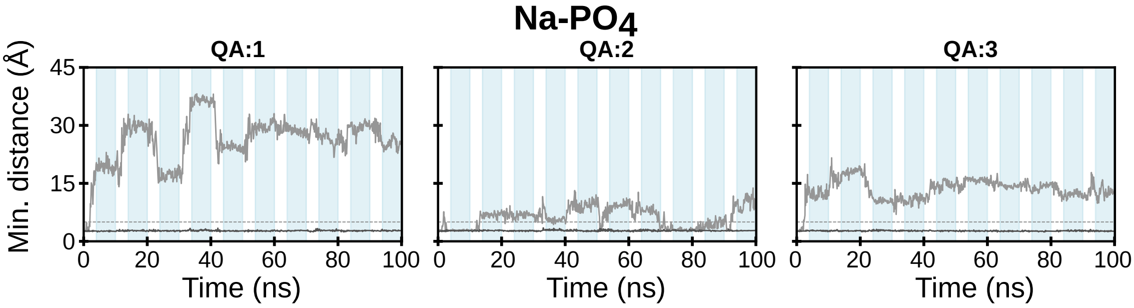


Figure S4: **Phosphate-mediated modulation of compact-state interactions:** Quenched annealing simulations of the hybrid MD-FG model in high salt condition (sodium phosphate). The minimum intramolecular distances between the $\alpha$C domain and the NT-A* (light grey) and NT-B* (dark grey) chains during quenched annealing simulations at pH 7 (three independent replicas) are plotted over the entire simulation time. The cooling cycles are highlighted in blue. The NT-A* and $\alpha$C domain interaction increases in all three systems, whereas the NT-B* and $\alpha$C specifiying the compact state of fibrinogen remains stable in all replicas.
